# GAP activity and a PAR-6-binding motif are essential for PAC-1 function in *C. elegans* embryogenesis

**DOI:** 10.64898/2026.11.28.769740

**Authors:** Olga D. Jarosińska, Mohamed Attaibi, Joren M. Woeltjes, Mike Boxem

## Abstract

Cell polarity depends on spatial control of the small GTPase Cdc42, a regulator of the Par6–aPKC complex. In *C. elegans*, regulation of CDC-42 activity by the RhoGAP PAC-1 (RhoGAP19D in *Drosophila* and ARHGAP21/23 in mammals) is important for radial polarization of early blastomeres, for junction organization in the embryonic epidermis, and, together with LGL-1, for polarization of embryonic epidermal epithelial cells. Here, we combine endogenous tagging and targeted mutagenesis to determine the contributions of the N-terminal, PH, GAP, and PAR-6-binding regions to PAC-1 localization and function. Full-length PAC-1 isoforms are enriched at apical junctions of embryonic and larval epithelia. The N-terminal region mediates localization to cell contacts and apical junctions, and is essential for radial polarization and junction organization, but is dispensable for PAC-1’s redundant role with LGL-1 in epidermal polarity. The PH domain contributes to membrane enrichment but is largely dispensable for PAC-1 functioning. In contrast, GAP activity and a four-residue ERDI motif required for PAR-6 binding are essential in each of four functional assays we performed. Mutating the ERDI motif disrupts PAR-6 binding in yeast two-hybrid assays without altering PAC-1 localization in blastomeres. Our results suggest that direct interaction with PAR-6 is essential for PAC-1 function, potentially by coupling GAP activity to the PAR-6–aPKC complex.

## Introduction

Cell polarity is a fundamental property of cells in unicellular and multicellular organisms. Polarization of cells is essential for processes like directional migration and asymmetric cell division, and for the functional organization of many cell types, including epithelial cells. Cell polarity arises from mutually antagonistic interactions between highly conserved cortical polarity regulators (Buckley and St Johnston, 2022; Campanale et al., 2017; Rodriguez-Boulan and Macara, 2014; St Johnston and Ahringer, 2010). One critical polarity regulator is Cdc42, a member of the Rho family of small GTPases that is conserved from yeast to mammals. In yeast, polarization of Cdc42 establishes the future site of bud formation (Wu et al., 2013). In multicellular organisms, Cdc42 regulates polarity in a broad range of cell types, including early embryonic cells, stem cells, and epithelial cells (Florian et al., 2012; Gotta et al., 2001; Pichaud et al., 2019).

Like most Rho GTPases, Cdc42 functions as a molecular switch, cycling between an active GTP-bound state and an inactive GDP-bound state (Olofsson, 1999; Schmidt and Hall, 2002). A key effector of active Cdc42 in cell polarity is the Par6–aPKC complex (Hutterer et al., 2004; Nunes de Almeida et al., 2019; Yamanaka et al., 2001). Within this complex, aPKC phosphorylates target proteins to exclude them from the anterior or apical domain of cells (Betschinger et al., 2003; Hong, 2018; Hurov et al., 2004; Yamanaka et al., 2003; Yamanaka et al., 2006). Par6 acts as a regulatory subunit that promotes membrane recruitment of aPKC and also helps maintain it in an inactive ternary complex with the basolateral polarity regulator Lgl (Bilder et al., 2000; Hutterer et al., 2004; Tanentzapf and Tepass, 2003). Active, GTP-bound Cdc42 binds to the semi-CRIB motif and adjacent PDZ domain of Par6, recruiting Par6–aPKC and triggering a conformational change that promotes kinase activity (Garrard et al., 2003). In *Drosophila* epithelial cells, this interaction also increases the affinity of Par6 for the apical polarity protein Crumbs, and subsequent handoff from Cdc42 to Crumbs may further stabilize active Par6–aPKC at the membrane (Dong et al., 2020; Nunes de Almeida et al., 2019; Whitney et al., 2016).

The activity of Cdc42 is regulated by guanine nucleotide exchange factors (GEFs) that promote the exchange of GDP for GTP, by guanine nucleotide dissociation inhibitors (GDIs) that keep Cdc42 in the inactive GDP-bound state, and by GTPase-activating proteins (GAPs) that inactivate Cdc42 by promoting its intrinsic GTPase activity (reviewed in (Bos et al., 2007)). In *C. elegans*, the GAP protein PAC-1 plays a key role in spatially restricting Cdc42 activity. PAC-1 was first identified as a regulator of radial polarization in early embryonic blastomeres. At this stage, PAC-1 localizes to sites of cell–cell contact where it inactivates CDC-42. This restricts active CDC-42 to the outer, contact-free surfaces of the embryonic blastomeres, leading to asymmetric recruitment of PAR-6/PKC-3 (Anderson et al., 2008; Chan and Nance, 2013; Klompstra et al., 2015). Later in embryonic development, PAC-1 regulates junctional actin organization and levels of apical junction proteins in epidermal epithelial cells (Zilberman et al., 2017). Consistent with this role, loss of *pac-1* disrupts elongation in *hmp-1(fe4)* embryos, in which adherens junction function is compromised (Zilberman et al., 2017). Finally, we recently found that PAC-1 acts redundantly with LGL-1 in the polarization of embryonic epidermal cells, likely by regulating the apical activity of PKC-3 and CDC-42 (Jarosińska et al., 2026).

The role of PAC-1 in epithelial polarization is conserved in Drosophila, where its ortholog RhoGAP19D is recruited to the lateral domain of follicle cells by the E-cadherin complex (Fic et al., 2021). There, RhoGAP19D inhibits Cdc42, restricting its activity to the apical domain. Loss of RhoGAP19D therefore results in ectopic lateral Cdc42 activity and an expansion of the apical domain (Fic et al., 2021). Mammals have two PAC-1 orthologs, ARHGAP21 and ARHGAP23 (Katoh and Katoh, 2004). ARHGAP21, originally termed ARHGAP10, also localizes to adherens junctions and regulates junctional α-catenin levels (Sousa et al., 2005). Additionally, ARHGAP21 was shown to have roles in Golgi-associated actin organization through the Arp2/3 complex and in cell migration and epithelial-mesenchymal transition, potentially via α-tubulin acetylation (Barcellos et al., 2013; Dubois et al., 2005). ARHGAP23 remains poorly characterized, and whether either protein regulates apical–basal polarity has not been established.

Full-length *C. elegans* PAC-1 contains a central pleckstrin homology (PH) domain and RhoGAP (GAP) domain, flanked by long N- and C-terminal regions predicted to be unstructured. The GAP domain is highly conserved in Drosophila RhoGAP19D and mammalian ARHGAP21/23 (Anderson et al., 2008; Fic et al., 2021). Sequence-based domain predictions identify a PH domain in PAC-1 and ARHGAP21/23 but not in RhoGAP19D, whereas AlphaFold structure predictions indicate that RhoGAP19D also contains a PH domain (Bertoni et al., 2026; Jumper et al., 2021). The *pac-1* locus additionally encodes N-terminally truncated isoforms that retain the GAP domain and the C-terminal region (Klompstra et al., 2015). The C-terminal region contains a 108-amino-acid segment that we previously showed can bind the PDZ domain of PAR-6 (Koorman et al., 2016). Finally, both RhoGAP19D and ARHGAP21/23 contain an N-terminal PDZ domain that is lacking from *C. elegans* PAC-1 (Anderson et al., 2008; Fic et al., 2021; Sanchez Bassères et al., 2002).

The GAP activity of PAC-1 is essential for its function. Catalytically inactive PAC-1 variants are unable to mediate radial polarization of PAR-6 in blastomeres, do not affect a CDC-42 biosensor when overexpressed, and cannot rescue the lethality of *hmp-1(fe4); pac-1* embryos (Zilberman et al., 2017). The N-terminal 574 amino acids of PAC-1, which we refer to as the N-terminal domain here, are both necessary and sufficient for localization to cell–cell contacts in blastomeres. PAC-1 proteins expressed from transgenes lacking this region are cytoplasmic, while the PAC-1 N-terminal domain alone localizes to cell–cell contacts (Klompstra et al., 2015). Recruitment through the N-terminal domain involves two redundant E-cadherin (HMR-1)-dependent mechanisms: one mediated by p120 catenin (JAC-1) through the linker protein PICC-1, and another dependent on α-catenin (HMP-1), possibly involving AFD-1/Afadin (Hall et al., 2024; Klompstra et al., 2015). In addition, localization of PAC-1 to contact sites can be mediated by a HMR-1-independent mechanism, as full-length GFP::PAC-1 still localizes properly in *hmr-1* mutant embryos. This HMR-1-independent mechanism requires both the N-terminal and PH domains, as PAC-1 lacking the PH domain was cytoplasmic in *hmr-1* mutants (Klompstra et al., 2015). Finally, using transgene rescue experiments, we previously showed that the PAR-6 binding region is required for radial polarization of PAR-6 (Koorman et al., 2016).

Most previous structure–function analyses of PAC-1 focused on radial polarization and relied on transgenes. It therefore remains unclear which domains are required when *pac-1* is expressed endogenously, and whether these requirements differ between cellular contexts. Here, we combine endogenous tagging and targeted mutagenesis to systematically investigate the contribution of the different PAC-1 domains to its localization and function. The N-terminal domain was essential for localization to cell–cell contacts in blastomeres and to apical junctions in differentiated epithelia. Its loss disrupted radial polarization and reduced viability of *hmp-1(fe4)* mutants but did not affect viability in an otherwise wild-type background or following *lgl-1* RNAi mutants. The PH domain contributed to PAC-1 membrane enrichment and to the exclusion of PAR-6 from cell contacts during radial polarization, but its loss did not affect viability in wild-type, *hmp-1(fe4)*, or *lgl-1(RNAi)* backgrounds. We also narrowed down the PAR-6-binding region to a short 4 amino acid ERDI motif. Both this motif and GAP domain activity were essential for all *pac-1* functions we examined. Together, our findings reveal context-dependent requirements for PAC-1 localization domains and suggest that interaction with PAR-6 is essential for PAC-1 function, potentially coupling its CDC-42 GAP activity to PAR-6–aPKC binding.

## Results

### Localization of PAC-1

As a first step in better understanding PAC-1 function, we characterized the expression and localization of PAC-1 during embryogenesis and larval development. The *pac-1* locus encodes six predicted isoforms (Sternberg et al., 2024) (Fig. 1A). Three are full-length isoforms (*pac-1a, b, f)* that differ by 1 amino acid (aa) encoded in exon 5 or by the use of an alternate last exon. Each full-length isoform contains the N-terminal domain that mediates recruitment of PAC-1 to cell–cell contact sites in blastomeres, the pleckstrin homology (PH) domain, the RhoGAP (GAP) domain, and the PAR-6 binding region. The remaining three predicted isoforms (*pac-1d, e, g)* have distinct transcription start sites resulting in N-terminally truncated protein products, with the shortest retaining only the GAP domain and PAR-6 binding region.

To analyze the localization of PAC-1, we generated two endogenous GFP fusion proteins by inserting the GFP coding sequences at the start codon of the three full-length isoforms (GFP::PAC-1) or within the second-to-last exon shared by all predicted isoforms (PAC-1::GFP) (Fig. 1A, alleles *mib227* and *mib373*, respectively). Both fusion proteins showed broad expression consistent with previous reports (Anderson et al., 2008; Hall et al., 2024; Klompstra et al., 2015). During embryonic development, PAC-1 was expressed in the blastomere stage, as well as in the pharynx, the intestine, and the epidermis (Fig. 1B). In larval stages, PAC-1 was present in the pharynx, gonads, oocytes, rectum (Fig. 1C), nerve ring, excretory canal, intestine (Fig. 1D), seam cells (Fig. 1E ii), uterus, and vulva (Fig. 1E iii). Although the expression patterns of GFP::PAC-1 and PAC-1::GFP were similar, they differed in several areas. First, PAC-1::GFP was present in the nerve ring and the excretory canal, where we did not detect GFP::PAC-1 (Fig. 1C, D). Second, while GFP::PAC-1 was present in the embryonic intestine, during larval development we only detected faint expression of PAC-1::GFP in this tissue (Fig. 1D, bottom panel).

**Figure 1.**
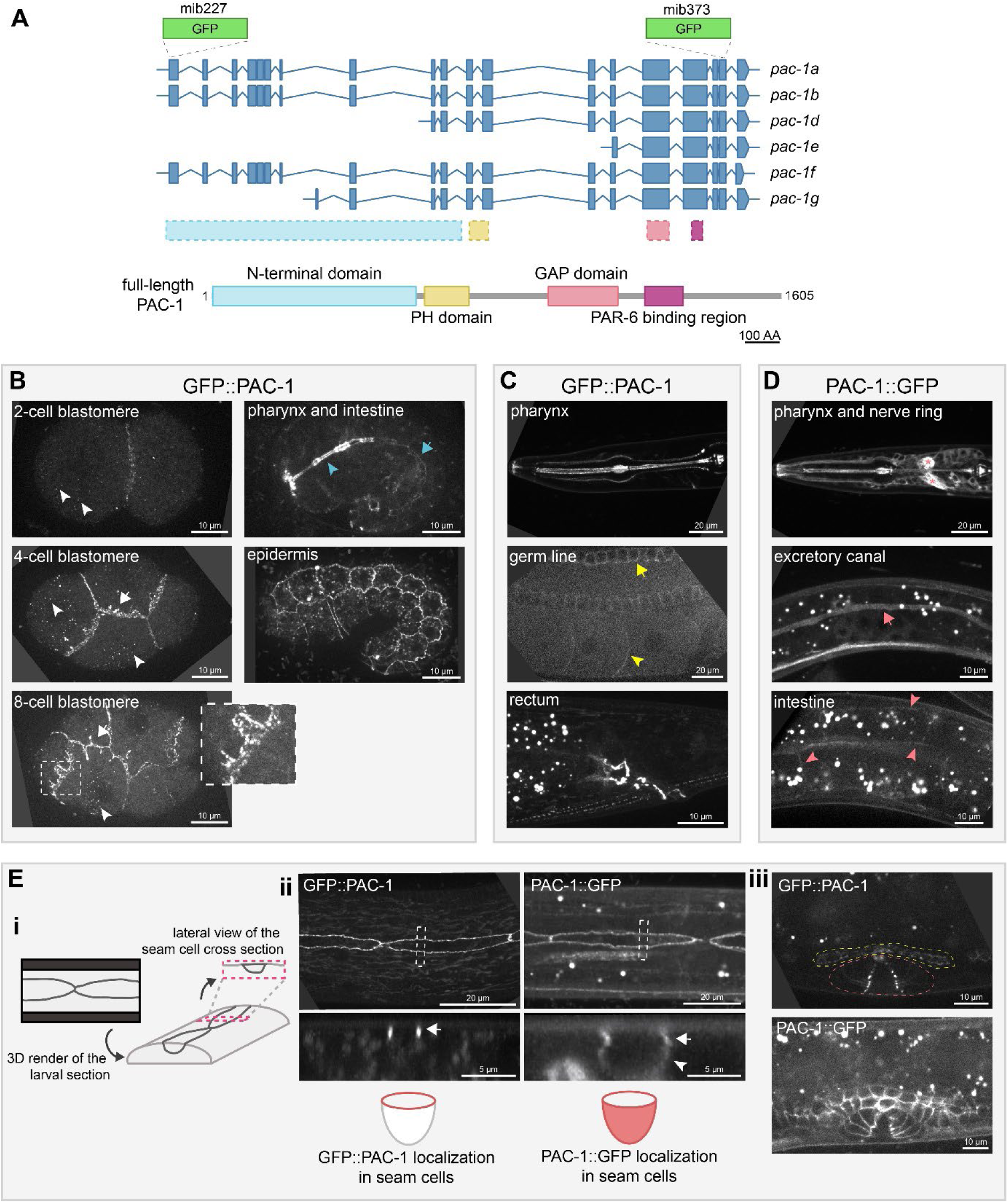
PAC-1 is broadly expressed in embryonic and larval tissues. (A) Genomic organization of *pac-1*, GFP insertion sites in alleles *mib227* (GFP::PAC-1) and *mib373* (PAC-1::GFP), and domain organization of full-length PAC-1. Colored rectangles below the gene model indicate domain-encoding regions. (B–D) Maximum-intensity projections of spinning-disk confocal stacks showing PAC-1 localization. (B) GFP::PAC-1 in embryos. White arrowheads indicate puncta on contact-free membranes; white arrows, lamellipodial extensions at cell–cell contacts; blue arrowhead, pharynx; blue arrow, intestine. (C) GFP::PAC-1 in larval tissues. Yellow arrow indicates the germ line and yellow arrowhead oocytes. (D) PAC-1::GFP in larval tissues. Pink asterisk indicates nerve ring; pink arrow the excretory canal; pink arrowheads intestinal basolateral membranes. (E) i. Schematic of seam cells imaging in (ii). ii. GFP::PAC-1 and PAC-1::GFP in the seam cells, with lateral views of boxed regions shown below. Arrows indicate apical junctions; arrowheads basolateral membranes. iii. GFP::PAC-1 and PAC-1::GFP in the vulva and uterus. Dashed outlines indicate the uterus (yellow) and vulva (pink). Strains used: BOX926 and BOX1392 (B, C); BOX1321 and BOX1393 (D); BOX1392 and BOX1393 (E).

We next examined the subcellular localization of PAC-1 in more detail. As previously shown, full length PAC-1 isoforms are present at cell–cell contacts of blastomeres from the two-cell stage onward (Fig. 1B left panels) (Anderson et al., 2008). Spinning disk confocal microscopy of early blastomeres revealed that GFP::PAC-1 localizes to these membranes in a punctate pattern (middle panel), which was not previously detected using transgene expression or antibody staining (Anderson et al., 2008; Klompstra et al., 2015). Furthermore, time-lapse imaging revealed GFP::PAC-1 localization to highly dynamic lamellipodial extensions at cell–cell contacts (Video 1). Finally, we observed GFP::PAC-1 puncta clustering in central areas of the contact-free surface of blastomeres (white arrowheads in Fig. 1B), resembling apical caps of the polarity proteins PAR-3 and PAR-6 (Dutta et al., 2019; Stolpner et al., 2023). As we previously showed that PAC-1 binds to PAR-6 (Koorman et al., 2016), we investigated whether PAC-1 and PAR-6 colocalize in these puncta using a strain expressing GFP::PAC-1 and PAR-6::mCherry. However, we did not detect overlap between the punctate signals of the two proteins (Fig. S1A).

In later embryos, GFP::PAC-1 localized to junctions in pharyngeal, intestinal, and epidermal cells, overlapping with the junctional marker DLG-1::mCherry (Fig. S1B). In larvae, GFP::PAC-1 was no longer detected in the intestine, and in the pharynx the GFP::PAC-1 signal no longer overlapped with DLG-1::mCherry (Fig. S1B). In seam cells and the vulva, we observed differences in the localization patterns of GFP::PAC-1, which tags only full-length isoforms, and PAC-1::GFP, which also tags the shorter isoforms (Fig. 1E). In both tissues, GFP::PAC-1 was highly enriched at apical junctions, with low levels detected at the lateral membrane. In contrast, PAC-1::GFP is present at the junctions but also strongly enriched at lateral membranes. Thus, shorter isoforms lacking the N-terminal domain appear to preferentially localize to the membranes and are not enriched at junctions.

Taken together, these data reveal widespread PAC-1 expression in embryos and larvae and show that PAC-1 isoforms have tissue-specific expression and localization patterns.

### Generation of domain-specific ***pac-1*** mutants and identification of a PAR-6-binding motif

To perform a comprehensive structure–function analysis of PAC-1, we generated four domain-specific mutants by CRISPR/Cas9 genome engineering. To generate a PH domain mutant, the entire PH domain was removed by excising the part of the *pac-1* locus encoding amino acids 598– 725 in PAC-1b (Fig. 2A). To generate a mutant lacking GAP activity, we substituted the conserved catalytic arginine of the RhoGAP domain (R984) with alanine (Fig. 2A). The corresponding mutation was previously shown to abolish the GAP activity of the human ortholog ARHGAP21 (Dubois et al., 2005).

To generate a mutant unable to localize to cell–cell contacts or junctions, we first attempted to identify candidate regions required for these localization patterns. The predicted disordered N-terminal domain of PAC-1 interacts with PICC-1 and is also required for the redundant HMP-1-dependent localization mechanism. However, AlphaFold3 complex structure predictions did not identify candidate binding interfaces with PICC-1 or potential interfaces with HMP-1 (Abramson et al., 2024). We therefore removed the full N-terminal domain (aa 2–574) previously shown to mediate localization (Fig. 2A).

To generate a PAR-6-binding mutant, we similarly attempted to narrow down the interaction interface. We predicted the structure of full-length PAC-1 in complex with PAR-6 using AlphaFold3 (Abramson et al., 2024). This identified a region of PAC-1 with low predicted positional error, consistent with a potential interaction with the PAR-6 PDZ domain (Fig. 2B). This predicted interaction region overlapped with the 108 aa long PAR-6 binding region we previously identified using the yeast two-hybrid (Y2H) system (Koorman et al., 2016). To refine the interaction interface further, we co-folded the experimentally derived binding region (amino acids 1221–1328) with PAR-6 (Fig. 2C). This analysis identified amino acids 1263–1272 as the predicted core of the interface with the PAR-6 PDZ domain. This region contains the sequence ERDI, which matches a consensus sequence (ExxI) present in the C-terminal Par6 PDZ-binding tails of mammalian CRB3, *D. melanogaster* Crumbs, and *C. elegans* CRB-3 (Lemmers et al., 2004) (Fig. 2D). We therefore co-folded PAR-6 with full-length PAC-1 in which either the ERDI motif or a four-amino acid stretch just upstream (GNYQ) was mutated to four alanines (AAAA). The substitution of ERDI with AAAA abolished the predicted interaction between PAC-1 and PAR-6 (Fig. 2E), whereas the mutation of GNYQ did not (Fig. S2).

We next experimentally tested the effect of these mutations on the PAC-1 – PAR-6 interaction using the Y2H system. As before, we fused the PDZ domain of PAR-6 to the activation domain (AD) of Gal4, and the PAR-6 binding region of PAC-1 (aa 1221–1328) to the DNA-binding (DB) domain. We tested four variants of this region: an unmodified control (frag. 1), a deletion of the full AlphaFold3-predicted contact site (aa 1263–1272, frag. 2), the ERDI-to-AAAA substitution (frag. 3), and the GNYQ-to-AAAA substitution (frag. 4) (Fig. 2F). The wild-type control fragment interacted with the PAR-6 PDZ domain, confirming our prior observations. As predicted, the 10 aa deletion and the ERDI to AAAA substitution disrupted the interaction with the PAR-6 PDZ. In contrast to our AlphaFold3 predictions, the GNYQ substitution also disrupted the PAC-1 – PAR-6 interaction (Fig. 2F).

Finally, we tested the effect of mutating the PAR-6 binding region on PAC-1 function *in vivo* (Fig. 2G). Deleting the full region previously identified by Y2H (aa 1221–1328) resulted in 4.6% embryonic lethality, similar to *pac-1(null)* mutants (4.6%) (Fig. 2H). Substitution of the ERDI motif with AAAA resulted in a similar level of embryonic lethality (3.3%), while substitution of the GNYQ sequence with AAAA caused less embryonic lethality (1.8%) (Fig. 2H). Together with the Y2H results, these data suggest that PAR-6 binding contributes to PAC-1 function and identify ERDI as an essential part of a short PDZ-binding motif (PBM). In further experiments, we used the ERDI to AAAA substitution to disrupt this interaction and refer to the mutant protein as PAC-1[ERDI-4A].

**Figure 2.**
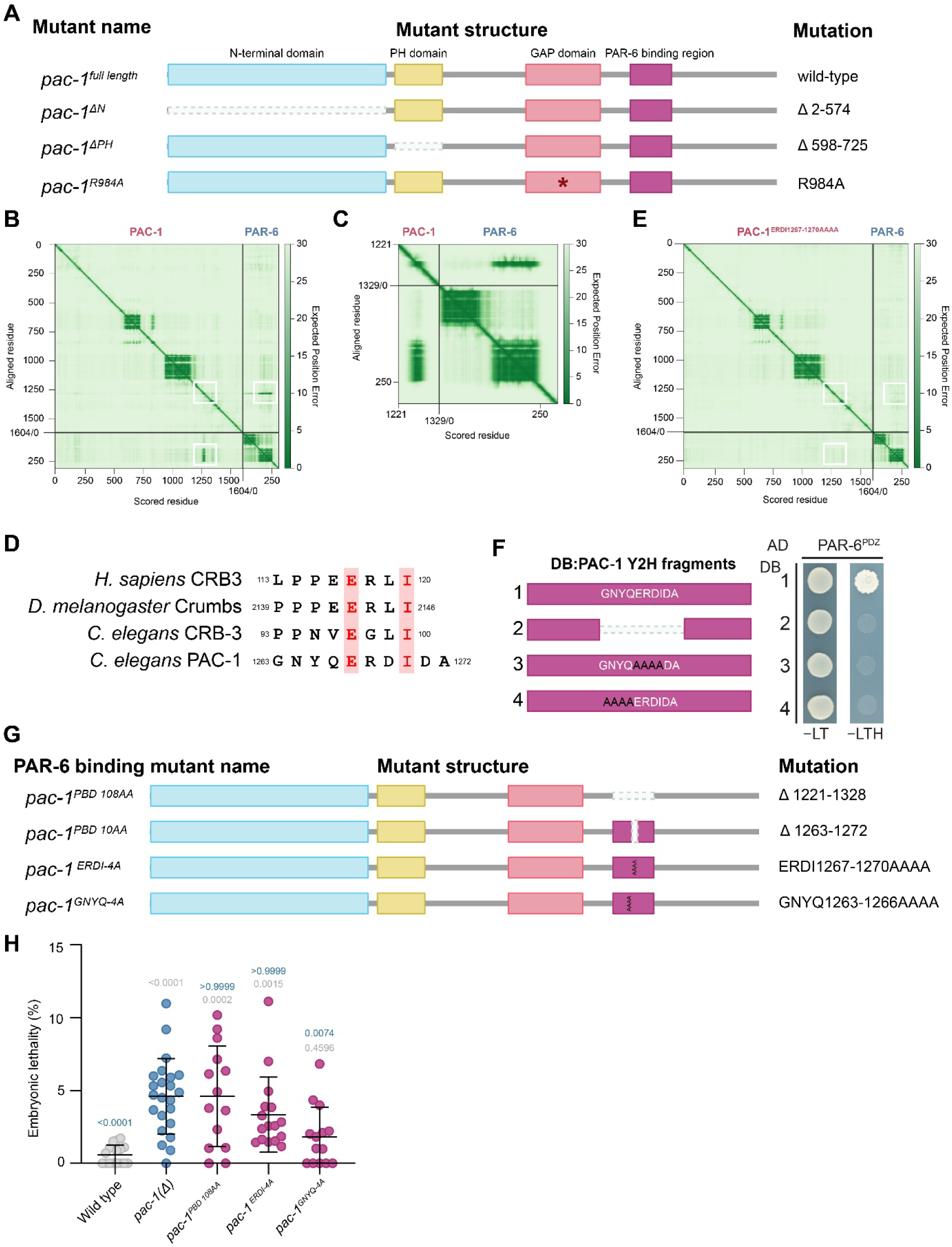
A four-residue ERDI motif in the PAC-1 C-terminal region mediates PAR-6 binding. (A) Schematics of the PAC-1 N-terminal (ΔN), PH (ΔPH), and GAP (R984A) domain mutants. Colored rectangles indicate the N-terminal domain (blue), PH domain (yellow), GAP domain (pink), and PAR-6-binding region (purple). Gray boxes with dotted lines indicate deletions; red asterisk, the R984A substitution. (B, C, E) AlphaFold3 models of PAR-6 with full-length PAC-1, ipTM = 0.54 (B), PAC-1 residues 1221–1328, ipTM = 0.39 (C), or full-length PAC-1 carrying the ERDI-to-AAAA substitution at residues 1267–1270, ipTM = 0.33 (E). White boxes highlight the predicted interaction region. (D) Alignment of the C-terminal sequences of human CRB3, *D. melanogaster* Crumbs, and *C. elegans* CRB-3 with an internal sequence of *C. elegans* PAC-1. Conserved residues are highlighted in red. (F) PAC-1 fragments tested for interaction with the PAR-6 PDZ domain by yeast two-hybrid (Y2H) analysis. PAC-1 fragments were fused to the Gal4 DNA-binding domain (DB), and the PAR-6 PDZ domain to the Gal4 activation domain (AD). Growth on medium lacking leucine, tryptophan, and histidine (−LTH) indicates an interaction. (G) Schematics of PAR-6-binding region mutants. (H) Embryonic lethality of PAR-6-binding region mutants. Data are mean ± SD; Kruskal–Wallis test with Dunn’s multiple comparisons test. P values indicate comparisons with wild type (gray) or *pac-1(null)* (blue). In plotted order: n = 16, 23, 14, 16, and 14 plates; total progeny = 1739, 2272, 1241, 1604, and 1308. Strains: CGC1, BOX907, BOX974, BOX1362, and BOX1363, respectively.

### N-terminal and PH domains mediate subcellular localization of PAC-1

To investigate the contribution of each PAC-1 domain to its subcellular localization, we generated the four domain mutants in the N-terminally GFP-tagged PAC-1 background. We first evaluated the importance of the domains during the early blastomere stage, where PAC-1 localizes to cell–cell contacts (Fig. 3A). We quantified PAC-1 membrane enrichment as the ratio of the cell–cell contact signal to the cytoplasmic signal (Fig. 3B). The PAC-1[ΔN] mutant lacked detectable GFP::PAC-1 signal at the membranes, consistent with the previous identification of this region as essential for cell contact localization (Klompstra et al., 2015). Among the remaining three domain mutants, only the PH deletion caused a significant reduction in PAC-1 membrane enrichment, as well as a reduction in absolute membrane levels (Fig. 3C, S3A). Thus, the PH domain contributes to the cell–cell contact localization of PAC-1. This modest effect was not previously reported, possibly because higher expression levels in earlier transgene-based experiments could have masked the contribution of the PH domain.

We next extended our analysis to later embryonic and larval tissues, focusing on the N-terminal and PH domains as these were the only domains affecting PAC-1 localization in blastomeres. The N-terminal domain was important for PAC-1 localization in all tissues we examined. In the embryo (Fig. 3D), deletion of the N-terminal domain resulted in a loss of junctional localization in the epidermis (Fig. 3D i vs. ii), pharynx (Fig. 3D iv vs. v), and the intestine (Fig. 3D iv vs. v) (5/5 embryos). PAC-1 mislocalized to lateral membranes, with weak signal in 4/5 embryos and strong signal in the remaining embryo (Fig. S3B). In contrast, loss of the PH domain did not disrupt the junctional localization of GFP::PAC-1 in the epidermis (5/5 embryos) (Fig. 3D i vs. iii) and pharynx (4/4 embryos) (Fig. 3D iv vs. vi). However, junctional GFP::PAC-1 signal in the intestine was reduced (4/4 embryos) (Fig. 3D vi).

In larvae, we investigated the subcellular localization of PAC-1 in the epidermis and vulva. Loss of the N-terminal domain abolished the PAC-1 signal at junctions in both tissues (Fig. 3E, F). In the epidermal seam cells, low levels of PAC-1 lacking the N-terminal domain were found at the basolateral membranes, whereas in the vulva we observed an increase in cytoplasmic PAC-1. Loss of the PH domain did not alter GFP::PAC-1 localization in the seam cells or vulva.

**Figure 3.**
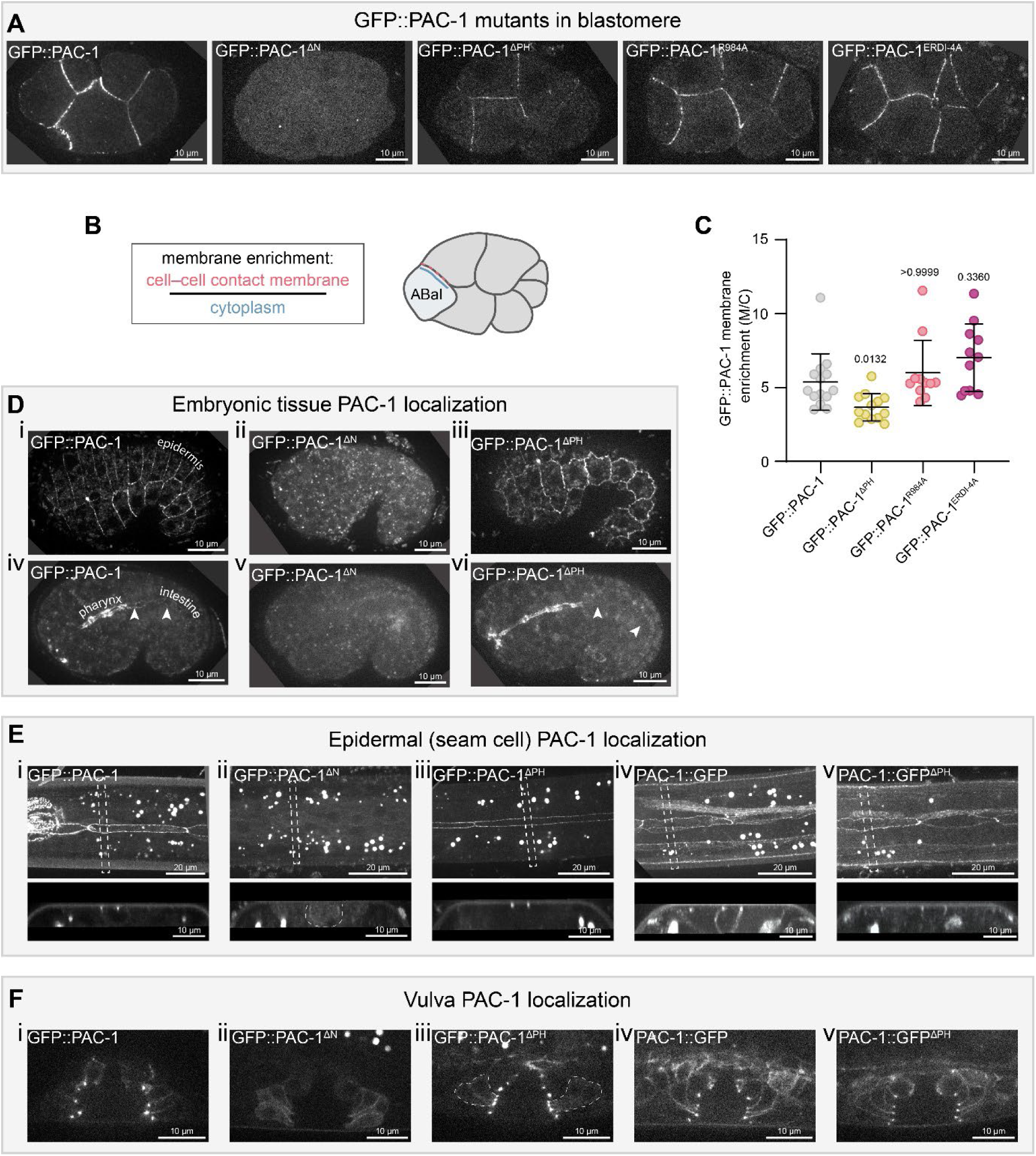
The N-terminal and PH domains contribute to PAC-1 localization in embryos and larvae. (A) Single-plane spinning-disk confocal images of GFP::PAC-1 in early embryos carrying the indicated domain mutations. (B) Schematic of the membrane enrichment analysis in C, calculated as the ratio of cell–cell contact to cytoplasmic fluorescence intensity. (C) GFP::PAC-1 membrane enrichment in domain mutants. Data are mean ± SD; Kruskal–Wallis test with Dunn’s multiple comparisons test. P values are shown. In plotted order: n = 14, 13, 11, and 11 embryos. (D–F) Maximum-intensity projections of spinning-disk confocal stacks. (D) GFP::PAC-1, GFP::PAC-1[ΔN], and GFP::PAC-1[ΔPH] in the embryonic epidermis, pharynx, and intestine. White arrowheads indicate the intestine. (E, F) GFP::PAC-1 and PAC-1::GFP in the seam cells (E) and the vulva (F) of [ΔN] and [ΔPH] mutants. Lateral views of the boxed regions are shown below (E); dashed outlines indicate vulval cells. Strains used: BOX926, BOX1328, BOX1382, BOX957, and BOX1359 (A); BOX926, BOX1382, BOX957, and BOX1359 (C); BOX1392, BOX1431, and BOX1382 (D); BOX1392, BOX1328, BOX1382, BOX1321, and BOX1425 (E); BOX926, BOX1328, BOX1382, BOX1321, and BOX1425 (F).

Because the PH domain contributed to PAC-1 membrane enrichment in blastomeres, and PAC-1::GFP showed stronger lateral membrane localization than GFP::PAC-1, we also examined the effect of PH domain deletion on PAC-1::GFP, which tags both long and short isoforms, in seam cells and the vulva. In the seam cells, loss of the PH domain resulted in reduced PAC-1::GFP localization to the lateral membranes, while localization at the apical junctions remained unchanged (Fig. 3E, compare panels iv and v). In the vulva, deletion of the PH domain did not appear to affect the localization of PAC-1::GFP, which remained associated with lateral membranes and apical junctions (Fig. 3F).

Taken together, the N-terminal domain was essential for PAC-1 localization to cell junctions in all tissues examined, while the PH domain played a more modest role in lateral membrane localization. Upon loss of the N-terminal domain, PAC-1 mislocalized to lateral membranes in epithelial cells, possibly through PH-domain-mediated membrane association.

### GAP domain activity is essential for PAC-1 function

Following identification of the domains important for PAC-1 localization, we evaluated their contributions to PAC-1 function using four assays. First, *pac-1(null)* mutants show ∼5% embryonic lethality, so we assessed the effect of PAC-1 domain mutants on overall embryonic viability (Anderson et al., 2008; Zilberman et al., 2017) (Fig. 4A). Second, PAC-1 is essential for radial polarization of PAR-6 in blastomeres (Anderson et al., 2008). To determine the effect of PAC-1 domain mutants on blastomere polarization, we calculated the polarity index of endogenously tagged PAR-6::GFP, defined as the average intensity at a contact-free surface divided by half of the average intensity at the cell–cell contact of the same cell (Fig. 4B, S4A, S4B). This calculation considers the presence of two opposing plasma membranes at the cell–cell contacts. We measured the contact between the anterior-most blastomere (ABal) and one of its PAR-6-expressing neighbors. Third, we previously demonstrated that combined loss of *pac-1* and *lgl-1* results in embryonic arrest due to defects in polarity and apical junctions in epidermal cells (Jarosińska et al., 2026). To identify which domains of PAC-1 play a role in this redundancy, we performed *lgl-1* RNAi on the different *pac-1* mutants (Fig. 4C). Finally, loss of PAC-1 was previously shown to increase the embryonic lethality of *hmp-1(fe4)* mutants in which binding of the α-catenin HMP-1 to actin is reduced (Zilberman et al., 2017). We therefore recreated the *hmp-1(fe4)* mutation by CRISPR/Cas9 in each of the PAC-1 domain mutants (Maiden et al., 2013) (Fig. 4D). Existing *hmp-1(fe4)* strains are relatively healthy, likely due to accumulation of unknown compensatory changes, but animals carrying a freshly recreated *fe4* allele are barely viable (Fig. S4C) (Jarosińska et al., 2026). Therefore, we could not quantitatively assess enhancement of embryonic lethality. Instead, we determined how many first-generation, sequence-verified *pac-1; hmp-1(fe4)* homozygous mutant animals gave rise to fertile progeny and a strain that could be maintained.

**Figure 4.**
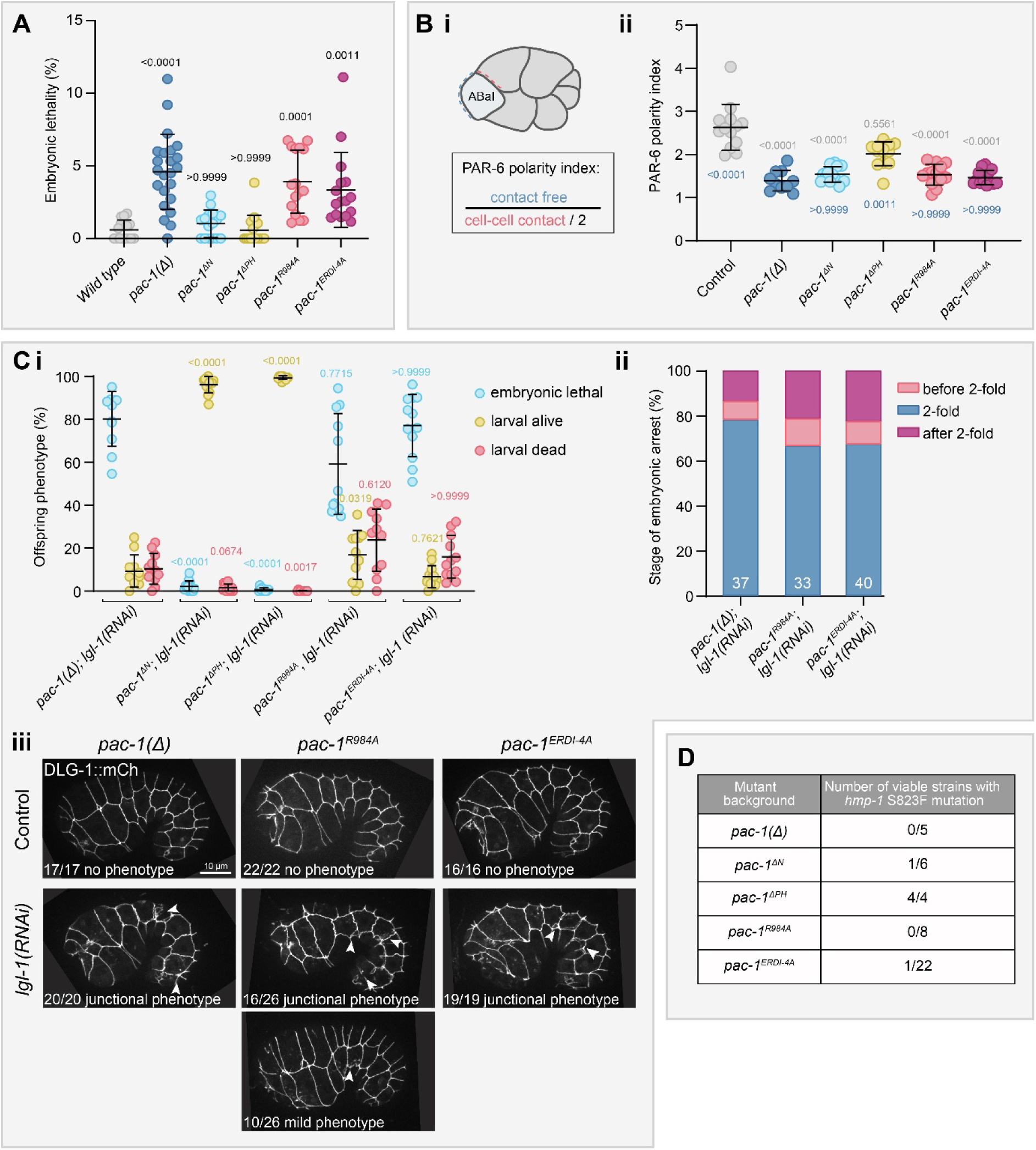
GAP activity and the ERDI motif are required for all PAC-1 functions examined. (A) Embryonic lethality of the different PAC-1 mutants. P values indicate comparisons with wild type. In plotted order: n = 16, 23, 16, 16, 16, and 16 plates; total progeny = 1739, 2272, 1595, 1931, 1510, and 1604. (B) i. Schematic of the PAR-6 polarity index calculation: contact-free membrane intensity divided by half the cell–cell contact intensity. ii. PAR-6 polarity index in *pac-1* mutants. P values indicate comparisons with wild type (gray) or *pac-1(null)* (blue). In plotted order: n = 13, 10, 13, 13, 13, and 13 embryos. (C) i. Offspring viability following *lgl-1* RNAi in *pac-1* mutants: embryonic lethality (blue), larval viability (yellow), and larval lethality (pink). In plotted order: n = 11, 13, 11, 11, and 12 plates; total progeny = 1110, 1728, 1380, 894, and 1555. ii. Distribution of embryonic arrest stages in *pac-1(null)*, *pac-1[R984A]*, and *pac-1[ERDI-4A]* mutants following *lgl-1* RNAi. Sample sizes are shown. iii. Maximum-intensity projections of spinning-disk confocal stacks showing DLG-1::mCherry in the same mutant backgrounds with and without *lgl-1* RNAi. Arrowheads indicate ectopic basal junctional signals or gaps in DLG-1 signal. All images are shown at the same scale. (D) Recovery of viable *pac-1; hmp-1(fe4)* strains. Values indicate the number of viable strains obtained relative to the number of sequence-verified homozygous parents tested. Data in A, B(ii), and C(i) are mean ± SD; Kruskal–Wallis tests with Dunn’s multiple comparisons tests. Each viability category in C(i) was analyzed separately. No statistical tests were applied in C(ii) or D. Strains used: CGC1, BOX907, BOX1381, BOX1318, BOX958, and BOX1362 (A); BOX1142, BOX1358, BOX1313, BOX1314, BOX1167, and BOX1337 (B); BOX907, BOX1381, BOX1318, BOX958, and BOX1362 (C(i)); BOX1358, BOX1167, and BOX1337 (C(iii)).

We first focused on the GAP domain, whose activity was previously shown to be required for radial polarization and whose loss resulted in enhancement of *hmp-1(fe4)* embryonic lethality. In all four functional assays, the catalytically inactive *pac-1[R984A]* mutant behaved similarly to complete loss of *pac-1*. In embryos, *pac-1[R984A]* showed 3.9% embryonic lethality, comparable to *pac-1(null)* animals (4.6%) and significantly higher than the control wild-type animals (0.6%) (Fig. 4A). Consistent with previous rescue experiments, loss of GAP activity also caused a significant decrease in the PAR-6 polarity index in blastomeres compared to the control, with values comparable to those observed in the *pac-1(null)* background (Fig. 4B). For both the *pac-1[R984A]* and the *pac-1(null)* mutant, the decreased polarity index resulted predominantly from increased PAR-6 levels at cell–cell contacts, while PAR-6 levels at contact-free surfaces were not significantly changed (Fig. S4B).

Inactivation of *lgl-1* by RNAi in *pac-1[R984A]* mutants resulted in ∼60% embryonic lethality, which was not statistically significantly different from *pac-1(null); lgl-1(RNAi)* controls (Fig. 4C i). Moreover, most dead embryos (67%) arrested at the two-fold stage, similar to *pac-1(null); lgl-1(RNAi)* embryos (Fig. 4C ii). In *pac-1[R984A]; lgl-1(RNAi)* embryos, we also examined junction integrity using DLG-1 as a marker. All embryos showed mild (10/26) or strong (16/26) lateral mislocalization of DLG-1, again mimicking the defects we previously found in *pac-1; lgl-1* animals (Fig. 4C iii). Finally, as for *pac-1(null); hmp-1(fe4)* animals, we could not establish a viable *pac-1[R984A]; hmp-1(fe4)* strain from eight homozygous, sequence verified parents (Fig. 4D). Taken together, these data demonstrate that GAP activity is essential for all PAC-1 functions examined, consistent with these functions depending on regulation of CDC-42 or other small GTPases.

### The N-terminal domain is required for blastomere radial polarization and junctional stability in embryonic epidermis

We next investigated how the localization of PAC-1 influences its function by examining the effects of deleting the N-terminal or PH domains. Deletion of either domain did not significantly increase embryonic lethality (Fig. 4A). We then assessed the polarization of PAR-6 in blastomeres. Loss of the N-terminal domain caused a significant decrease in polarity index, comparable to that observed in *pac-1(null)* mutants (Fig. 4B). Loss of the PH domain caused a small but significant increase in absolute levels of PAR-6 at sites of cell–cell contact, though the polarity index was not significantly decreased (Fig. 4B and S4B).

To determine the importance of PAC-1 localization for its redundancy with LGL-1 during embryonic development, we examined embryonic lethality following *lgl-1* RNAi in mutants lacking either the N-terminal or PH domain. Deletion of either domain did not significantly increase lethality compared to controls; approximately 96% viability was observed in N-terminal domain mutants and 99% in PH mutants, compared to only 10% viability in *pac-1(null); lgl-1(RNAi)* animals (Fig. 4C i). Finally, we recreated the *hmp-1(fe4)* mutation in *pac-1[ΔN]* and *pac-1[ΔPH]* mutant animals. We were able to obtain viable *hmp-1(fe4); pac-1[ΔPH]* strains from 4/4 sequence-verified parents, but only a single viable *hmp-1(fe4); pac-1[ΔN]* strain from 6 sequence-verified parents (Fig. 4D). Thus, loss of N-terminal domain enhanced the *hmp-1(fe4)* phenotype, while loss of the PH domain showed no detectable enhancement.

Together, our data indicates that the N-terminal domain is important for PAC-1 function in radial polarization of blastomeres and junction regulation, but not for overall viability or PAC-1’s redundant role with LGL-1 in epidermal epithelial polarity. Loss of the PH domain modestly increased PAR-6 levels at cell–cell contacts in blastomeres but did not affect the other functional assays. These data are consistent with the more modest role of the PH domain in PAC-1 localization compared to the N-terminal domain. Finally, the difference in effect of N-terminal domain deletion on *hmp-1(fe4)* and *lgl-1(RNAi)* supports distinct roles in junction organization and cell polarity for PAC-1.

### The PAR-6 binding motif is crucial for PAC-1 function

We next examined the effect of mutation of the fourth and least characterized PAC-1 region, the PAR-6 binding motif, in the four functional assays. Interestingly, in each assay, mutating the ERDI motif to AAAA caused defects similar to those caused by complete loss of PAC-1. First, embryonic lethality was comparable to that observed in the inactive GAP domain mutant and *pac-1(null)* animals, and significantly higher than in wild-type control (Fig. 4A). Second, the polarity index in *pac-1[ERDI-4A]* mutants was significantly decreased, driven by elevated PAR-6 levels at cell–cell contacts (Fig. 4B, S4B). Third, *lgl-1(RNAi)* in *pac-1[ERDI-4A]* mutants induced ∼80% embryonic lethality, comparable to the *pac-1(null); lgl-1(RNAi)* control (Fig. 4C i). Of the lethal embryos, 68% arrested at the two-fold stage, consistent with the most common arrest stage in *pac-1(null); lgl-1(RNAi)* controls (Fig. 4C ii). We further investigated whether the arrest was associated with DLG-1 junctional defects. Indeed, *pac-1[ERDI-4A]; lgl-1(RNAi)* embryos showed lateral mislocalization of DLG-1 and gaps in the DLG-1 signal in embryonic epidermal cells (19/19 embryos investigated) (Fig. 4C iii). Finally, we assessed the role of PAR-6 binding in junction stability regulation by generating animals carrying the *hmp-1(fe4)* mutation in the PAC-1[ERDI-4A] background. We were able to obtain only a single viable *pac-1[ERDI-4A]; hmp-1(fe4)* strain from 22 homozygous parents tested, indicating that disruption of the ERDI motif strongly enhances the *hmp-1(fe4)* phenotype.

Collectively, these findings demonstrate that the PAR-6-binding motif is essential for all examined functions, suggesting that PAR-6 binding is an important aspect of CDC-42 regulation by PAC-1.

## Discussion

Here, we used endogenous GFP tagging and targeted mutagenesis of *pac-1* to dissect the contribution of the N-terminal, PH, GAP, and PAR-6-binding regions of PAC-1 to its localization and function. PAC-1 was broadly expressed in embryonic and larval tissues. In epithelial cells, full-length GFP::PAC-1 isoforms were enriched at cell junctions while comparison with C-terminally tagged PAC-1::GFP suggests that truncated isoforms additionally localized to lateral membranes. The requirement for the N-terminal junctional localization domain differed between the PAC-1 functions we examined, while GAP activity and a four-residue ERDI motif that mediates binding to PAR-6 were uniformly required.

Several of our findings confirm and extend previous observations. The N-terminal region of PAC-1 was previously shown to mediate localization to cell–cell contacts in blastomeres (Klompstra et al., 2015). We now show that this region is also required for junctional enrichment of endogenous PAC-1 in embryonic and larval epithelia. PAC-1[ΔN] associated weakly with lateral membranes, possibly through a PH-domain-dependent mechanism distinct from the N-terminal-dependent recruitment mechanisms described in blastomeres (Klompstra et al., 2015). The synergy we observed between loss of the N-terminal domain and *hmp-1(fe4)* is consistent with the enhancement of *hmp-1(fe4)* by loss of PICC-1 or JAC-1 (Zilberman et al., 2017), which recruit PAC-1 to cell contacts (Klompstra et al., 2015).

The PH domain made only a minor contribution to PAC-1 localization and function. Loss of the PH domain reduced PAC-1 membrane enrichment and modestly increased PAR-6 levels at cell–cell contacts in blastomeres, but did not affect the other PAC-1 functions examined. This agrees with the observation that transgenically expressed PAC-1 lacking the PH domain localized to cell contacts and rescued radial polarization of *pac-1* mutants, although to a lesser extent than wild-type PAC-1 (Klompstra et al., 2015).

Finally, transgene rescue experiments previously showed that GAP activity is essential for restoring radial polarization and rescuing the lethality of *hmp-1(fe4); pac-1(xn6)* embryos (Anderson et al., 2008; Zilberman et al., 2017). Consistent with this, our *pac-1[R984A]* mutant showed defects in all PAC-1 functions examined, including a strong synergistic lethal phenotype in combination with *lgl-1(RNAi)*.

Our most surprising finding is that a four-amino-acid PAR-6-binding motif is essential for all PAC-1 functions examined. We previously identified a larger 108 aa PAR-6 binding region that was necessary for transgene rescue of radial polarization (Koorman et al., 2016). We extend these observations by identifying an ERDI motif required for PAR-6 binding and showing that endogenously replacing ERDI with AAAA phenocopies *pac-1(null)* and *pac-1[R984A]* alleles in each of our four functional assays. Unlike the Crumbs ERLI motifs, which are located at the extreme C-terminus, the ERDI motif is internal. However, the *Drosophila* Par-6 PDZ domain was shown to be able to bind to an internal sequence in Pals1 (Penkert et al., 2004). Our AlphaFold3 models and yeast two-hybrid data are consistent with PAC-1–PAR-6 using a similar internal mode of recognition. A caveat of these experiments is that we cannot exclude that the ERDI-to-AAAA substitution disrupts PAC-1 in a way unrelated to PAR-6 binding. However, the ERDI motif is located in a large region predicted to be unstructured, and PAC-1[ERDI-4A] localizes normally in blastomeres.

How could PAR-6 binding contribute to the function of PAC-1? The finding that the ERDI and GAP domain mutants have similar effects in all four functional assays suggests that PAR-6 binding and GAP activity are mechanistically related. One possibility is that PAR-6 binding recruits PAC-1 to a specific pool of CDC-42 that is bound to PAR-6–PKC-3. However, PAC-1 is unlikely to inactivate CDC-42 while CDC-42 is bound to PAR-6, as GAP proteins and CRIB-containing effector proteins like PAR-6 both occupy the switch regions of Cdc42. Instead, PAC-1 may inactivate CDC-42 localized in proximity or as it dissociates from PAR-6. Another possibility is that PAR-6 binding is a more general requirement for PAC-1 activity, for example by allosterically promoting GAP activity. In either model, association of PAC-1 with PAR-6 may help it locally outcompete RhoGEFs present at cell contacts (Chan and Nance, 2013). Mammalian Par6 also binds the RhoGEF Ect2 (Liu et al., 2004), and *C. elegans* ECT-2 activates CDC-42 in blastomeres (Chan and Nance, 2013). PAR-6 may therefore help to coordinate both activation and inactivation of CDC-42. Whether the interaction with PAR-6 is conserved in other species is unknown. However, RhoGAP19D and ARHGAP21/23 carry an N-terminal PDZ domain that is absent from PAC-1. Thus, these proteins may use different interactions to regulate their localization or activity.

A limitation of these models is that, while our data indicate that the ERDI motif is required for PAR-6 binding, we cannot exclude that defects are due to loss of binding to other PDZ-domain proteins. Moreover, in blastomeres PAC-1 has been proposed to regulate aPKC at least in part independently of CDC-42 (Stolpner et al., 2023). Since we could not directly assess CDC-42 activity in these experiments, it remains possible that binding to PAR-6 (or another PDZ-domain protein) regulates PAC-1 activity toward a different small GTPase.

In contrast to GAP activity and the ERDI motif, the N-terminal localization domain was not essential in all functional assays. In blastomeres, loss of the N-terminal domain prevented PAC-1 enrichment at cell contacts and disrupted radial polarization of PAR-6. During embryonic elongation loss of the N-terminal domain enhanced embryonic lethality of *hmp-1(fe4)* mutants. However, the N-terminal domain was dispensable for embryonic viability and for the redundant role with LGL-1 in epidermal polarity. These results suggest that, in the embryonic epidermis, junctional enrichment of PAC-1 is essential for its regulation of junction protein levels and/or F-actin organization, while a lateral or cytoplasmic pool of PAC-1 suffices for apical–basal polarity establishment.

Recruitment to cadherin-based junctions appears to be a conserved feature of PAC-1 family proteins. *Drosophila* RhoGAP19D is recruited to the lateral membrane by α-catenin (Fic et al., 2021), and mammalian ARHGAP21 binds α-catenin and localizes to cell–cell junctions (Sousa et al., 2005). In addition, ARHGAP21 was identified in proximity labeling experiments with Afadin (Goudreault et al., 2022), raising the possibility that Afadin contributes to ARHGAP21 junctional recruitment analogous to the suggested role of AFD-1 in promoting PAC-1 enrichment at cell contacts in *C. elegans* (Hall et al., 2024).

In summary, our structure–function analysis of endogenous PAC-1 shows that its localization domains are important for a subset of PAC-1 functions, whereas GAP activity and a short PAR-6-binding motif are required for all functions examined. Our findings suggest that physical interaction with the PAR-6–aPKC complex contributes to the spatial control of CDC-42 activity by PAC-1.

## Materials and Methods

### ***C. elegans*** strains and culture conditions

*C. elegans* strains were cultured under standard conditions (Brenner, 1974). Only hermaphrodites were used, and all experiments, unless stated otherwise, were performed with animals grown at 15 °C on Nematode Growth Medium (NGM) agar plates seeded with *Escherichia coli* OP50 bacteria. Table 1 contains a list of all the strains used. All strains were derived from N2 or CGC1.

**Table 1.** List of *C. elegans* strains used in the study.

| **Strain** | **Genotype** | **Source** |
|---|---|---|
| CGC1 | *wild-type* | CGC |
| BOX907 | *pac-1(mib269[III: 8494328..8519244]) III* | (Jarosińska et al., 2026) |
| BOX926 | *pac-1(mib227[GFP::pac-1]) III* | This study |
| BOX957 | *pac-1(mib265[GFP::pac-1[R984A]]) III* | This study |
| BOX958 | *pac-1(mib266[pac-1[R984A]]) III* | This study |
| BOX974 | *pac-1(mib268[pac-1[ΔPBD(Δaa1221–1328)]]) III* | This study |
| BOX1142 | *par-6(mib30[par-6::AID::eGFP-LoxP]) I; dlg-1(mib23[dlg-1::mCherry-LoxP]) X* | This study, *par-6* from (Castiglioni et al., 2020), *dlg-1* from (Kroll et al., 2021) |
| BOX1155 | *pac-1(mib314[pac-1::mIAA7::GFP[Δaa1263-1272]]) III* | This study, *pac-1::mIAA7::GFP* from (Jaro-sińska et al., 2026) |
| BOX1167 | *par-6(mib30[par-6::AID::eGFP-LoxP]) I; pac-1(mib318[pac-1[R984A]]) III; dlg-1(mib23[dlg-1::mCherry-LoxP]) X* | This study |
| BOX1313 | *par-6(mib30[par-6::AID::eGFP-LoxP]) I; pac-1(mib473[pac-1[Δaa2–574]]) III; dlg-1(mib23[dlg-1::mCherry-LoxP]) X* | This study |
| BOX1314 | *par-6(mib30[par-6::AID::eGFP-LoxP]) I; pac-1(mib475[pac-1[Δaa598-725]]) III; dlg-1(mib23[dlg-1::mCherry-LoxP]) X* | This study |
| BOX1318 | *pac-1(mib411[pac-1[Δaa598-725]]) III* | This study |
| BOX1321 | *pac-1(mib373[pac-1::GFP]) III* | This study |
| BOX1328 | *pac-1(mib410[GFP::pac-1[Δaa2-574]]) III* | This study |
| BOX1337 | *par-6(mib30[par-6::AID::eGFP-LoxP]) I; pac-1(mib396[pac-1[ERDI1267-1270AAAA]]) III; dlg-1(mib23[dlg-1::mCherry-LoxP]) X* | This study |
| BOX1348 | *hmp-1(mib386[S823F]) V* | (Jarosińska et al., 2026) |
| BOX1358 | *par-6(mib30[par-6::AID::eGFP-LoxP]) I; pac-1(mib269[III: 8494328..8519244]) III; dlg-1(mib23[dlg-1::mCherry-LoxP]) X* | This study |
| BOX1359 | *pac-1(mib395[GFP::pac-1[ERDI1267-1270AAAA]]) III* | This study |
| BOX1362 | *pac-1(mib474[pac-1[ERDI1267-1270AAAA]]) III* | This study |
| BOX1363 | *pac-1(mib397[pac-1[GNYQ1263-1266AAAA]]) III* | This study |
| BOX1381 | *pac-1(mib408[pac-1[Δaa2-574]]) III* | This study |
| BOX1382 | *pac-1(mib409[GFP::pac-1[Δaa598-725]]) III* | This study |
| BOX1392 | *pac-1(mib227[GFP::pac-1]) III; dlg-1(mib23[dlg-1::mCherry-LoxP]) X* | This study |
| BOX1393 | *pac-1(mib373[pac-1::GFP]) III; dlg-1(mib23[dlg-1::mCherry-LoxP]) X* | This study |
| BOX1416 | *par-6(mib25[par-6::mCherry-LoxP]) I; pac-1(mib227[GFP::pac-1]) III* | This study |
| BOX1425 | *pac-1(mib439[pac-1::GFP[Δaa598-725]]) III* | This study |
| BOX1431 | *pac-1(mib410[GFP::pac-1[Δaa2-574]]) III; dlg-1(mib23[dlg-1::mCherry-LoxP]) X* | This study |

### CRISPR

All genome engineering was done by injection of Cas9–guide RNA complexes and PCR amplified or oligonucleotide repair templates designed according to protocol using the dominant *rol-6(su1006)* containing plasmid pRF4 as a marker (Ghanta and Mello, 2020). PCR amplification, using Sp9 modified primers, was done using Q5 Hot Start High-Fidelity DNA Polymerase (Ghanta and Mello, 2020). GFP repair templates were PCR-amplified from pJRK86 (Addgene #173743). The generated animals were sequenced for correct gene editing. Guide RNA sequences, repair templates, and primers are listed in Table 2.

**Table 2.**
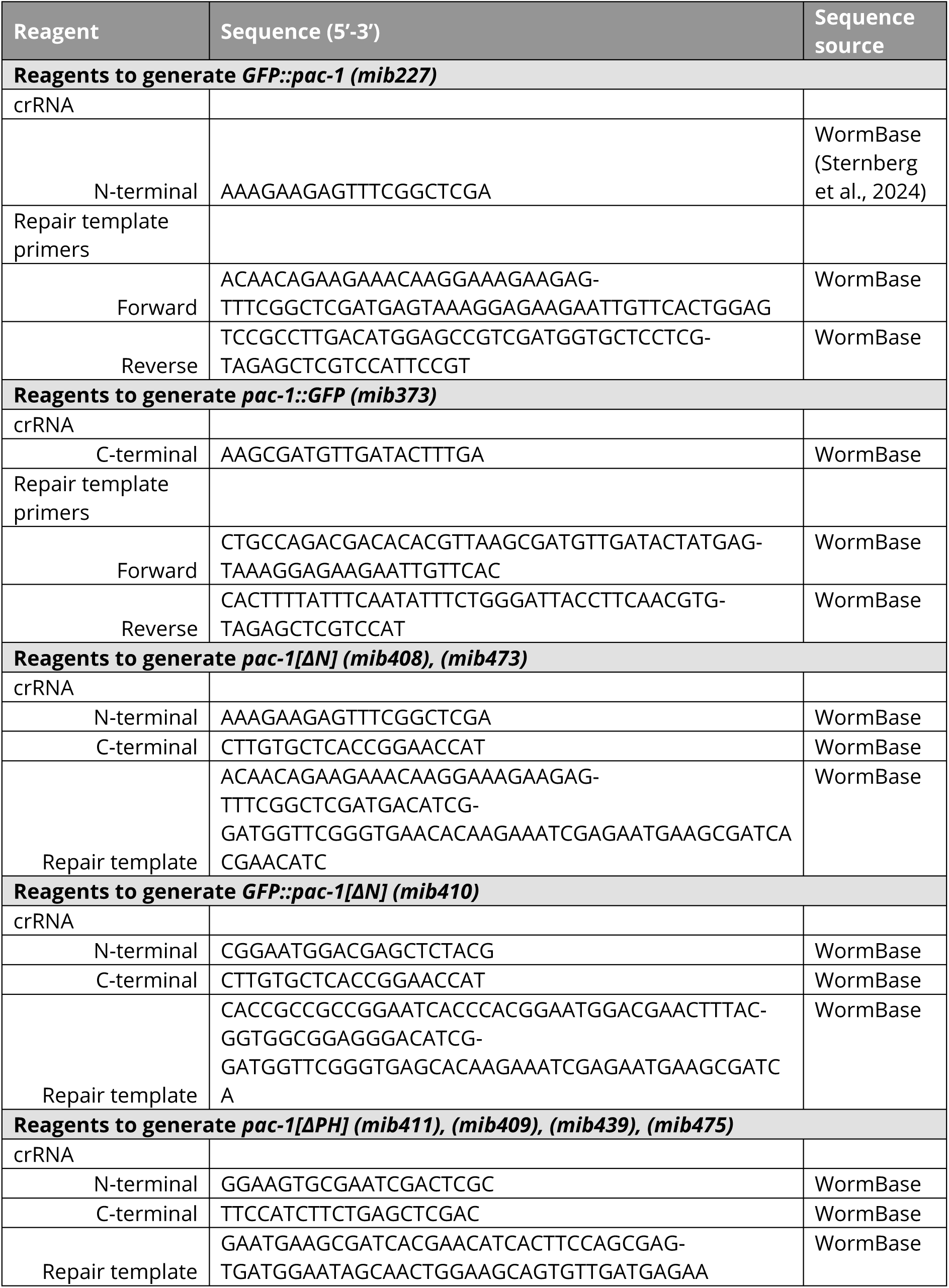
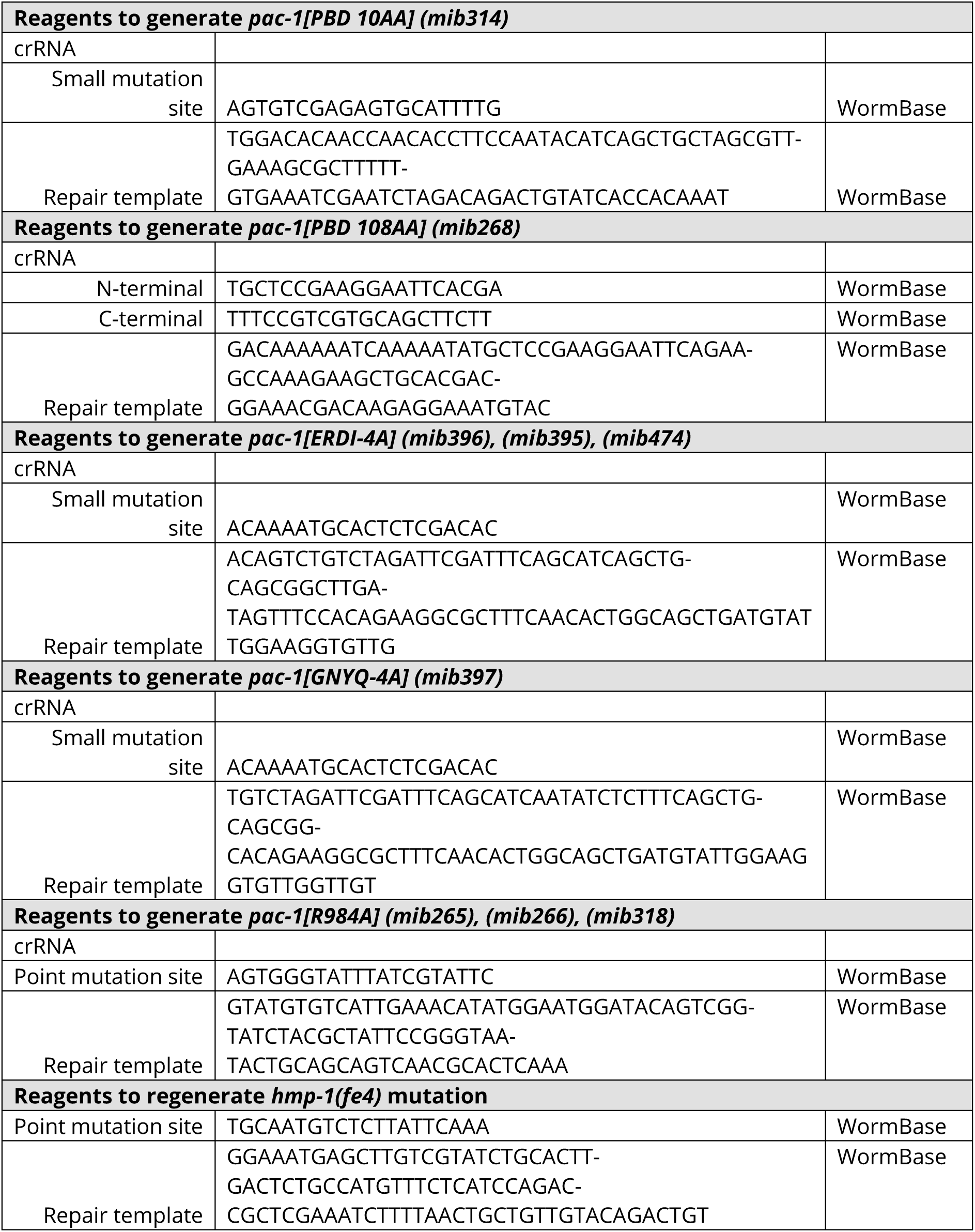
List of guide RNAs and primers used to generate the CRISPR-edited animals.

### Embryonic viability

To obtain young adults, L4 larvae were placed on NGM + OP50 plates at 20 °C overnight. Young adult animals were cultured at 15 °C on NGM + OP50 plates and allowed to lay eggs for 24–36 h. Animals were subsequently removed, and after 24 h the number of unhatched eggs was counted as embryonic lethal, young dead larvae were counted as dead animals and live animals were counted as live animals.

### RNAi

To perform RNAi, young adults were injected with dsRNA targeting *lgl-1*. To generate dsRNA, the *lgl-1* clone from the Ahringer RNAi library, supplied through Source BioScience, was amplified using Q5 Hot Start High-Fidelity DNA Polymerase (New England Biolabs). The PCR product was used as a template for *in vitro* dsRNA synthesis using MEGAscript T7 Transcription Kit (Thermo Fisher Scientific). The resulting dsRNA was diluted 1:4 in RNase-free water prior to microinjection and kept at −80 °C. The injected animals were kept at 15 °C for 24 h, then transferred to new plates, and used for viability assays.

### ***hmp-1(fe4)*** enhancement analysis

Animals with the different *pac-1* domain mutations were injected with the CRISPR mix to regenerate the *hmp-1(fe4)* mutation (S823F substitution). From each injected animal, all F1 rollers were singled out and allowed to lay eggs. From the F2 offspring of the rollers, F2 animals with the *hmp-1(fe4)* phenotype were singled out and allowed to lay eggs. Next, animals were sequence verified for the *hmp-1(fe4)* mutation: If the F1 roller produced unviable or very deformed offspring, it itself was sent for sequencing. Otherwise, its F2 offspring were sequenced. If the mutation was correct, a viable strain was generated if possible (defined as maintainable for at least 3 further generations). If all the offspring were dead or unable to produce offspring, the line was counted as ‘non-viable’.

### AlphaFold3 modeling

The 3D structures and potential interactions between PAC-1 and PAR-6 were modeled using AlphaFold3 (Abramson et al., 2024). Protein sequences were obtained from UniProt (PAC-1: P34288-2, amino acids 1-1604 and 1221-1328; PAR-6: Q9NAN2-1, amino acids 1-309) and submitted to the AlphaFold Server using default parameters.

### Imaging

Imaging *C. elegans* was done by mounting embryos or larvae on a 5% agarose pad in a 10 mM Tetramisole solution in M9 (22 mM KH_2_PO_4_, 42 mM Na_2_HPO_4_, 85 mM NaCl, 1 mM MgSO_4_) buffer to induce paralysis. DIC imaging was performed using an upright Zeiss Axio Imager Z2 microscope using a 100× 1.4 NA objective and a Zeiss Axiocam 503 monochrome camera, driven by Zeiss Zen Blue Software version 3.3. Spinning disk confocal imaging was performed using a Nikon Ti-U microscope driven by MetaMorph Microscopy Automation and Image Analysis Software version 7.10.5.476 (Molecular Devices) and equipped with Yokogawa CSU-X1-M1 confocal head and a Prime BSI sCMOS camera (Teledyne Photometrics), using Nikon CFI Plan-APO λ 60× or 100× 1.4 NA objectives. Imaging on the Zeiss Axiocam 503 and Nikon Ti-U was done in a temperature-controlled room, at 20 °C.

All stacks were obtained at 0.25 µm intervals. Images were analyzed and processed using Fiji 1.54p and Imaris 10.2.0. For quantifications, the same laser power, exposure times, and z-stack sizes were used within experiments.

Single plane images for the time-lapse imaging of GFP::PAC-1 in blastomeres were acquired every 10 seconds, for 6 minutes. The video was bleach corrected using the Fiji simple ratio setting.

### Determining the PAR-6 polarity index

For live 6–8 cell embryos expressing PAR-6::GFP, GFP intensities were measured at the contact-free membrane of the anterior-most blastomere (ABal) and at a cell–cell contact membrane between ABal and another cell expressing PAR-6::GFP. Intensities were measured by drawing a 30-pixel wide line along the membrane. At each position along the line, the maximum intensity across its width was extracted, and these maxima were averaged along the line. A background value measured as the mean value of a 50-pixel radius circle in an empty part of the image was subtracted before the ratio calculation. The polarity index was then calculated as the intensity at contact free membrane divided by the half of the intensity at the cell–cell contact membrane.

### Determining the PAC-1 membrane enrichment

For live 6–8 cell embryos expressing GFP::PAC-1, GFP intensities were measured at a cell–cell contact membrane between the anterior-most blastomere (ABal) and another cell expressing GFP::PAC-1, as well as within the cytoplasm of ABal. Intensities were measured by drawing a 30-pixel wide line along the membrane and at a parallel position in the cytoplasm. At each position along the line, the maximum intensity across its width was extracted, and these maxima were averaged along the line. A background value measured as the mean value of a 50-pixel radius circle in an empty part of the image was subtracted before the ratio calculation. The enrichment was then calculated as the ratio between cell–cell contact and cytoplasmic intensities.

### Yeast two-hybrid assay

Sequences encoding PAC-1 fragments, as indicated in Fig. 2F, were PCR amplified from lysed *C. elegans* strains containing their respective PAC-1 mutation: CGC1 for frag. 1, BOX1155 for frag. 2, BOX1362 for frag. 3 and BOX1363 for frag. 4. PAR-6 fragment was PCR amplified from a mixed-stage cDNA library. Primers used for amplification are found in Table 3. The PAC-1 fragments were digested with AscI and NotI and cloned into the Gal4-DB vector pMB28 and the PAR-6 fragment was cloned into the Gal4-AD vector pMB29 (Koorman et al., 2016). They were subsequently transformed into DH5α competent *E. coli* cells. The inserted fragments were verified by Sanger sequencing. The obtained plasmids (Table 4) were transformed into *Saccharomyces cerevisiae* strains Y8930 (MATα) and Y8800 (MATa) by TE/LiAc transformation (Schiestl and Gietz, 1989). Yeast pairs were mated for 4 h in YEPD medium and then transferred to –Leu –Trp selection plates to select diploids carrying both plasmids. Diploid yeast was then transferred to –Leu –Trp –His plates and allowed to grow for 2 days at 30 °C to assess the interaction. Colonies growing on –Leu –Trp –His indicate presence of protein-protein interaction. Control pairs used were described previously (Koorman et al., 2016).

**Table 3.**
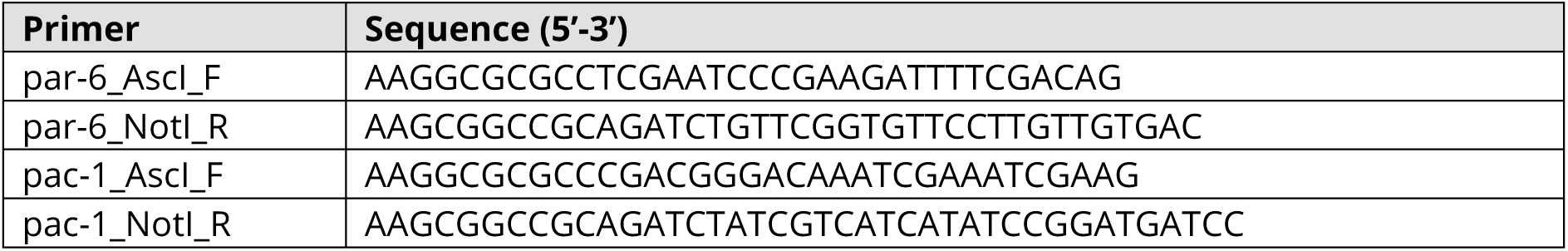
List of primers used to amplify PAC-1 and PAR-6 fragments for Y2H plasmids.

**Table 4.** Plasmids generated for the Y2H assay.

| **Plasmid name** | **Description** |
|---|---|
| pJW031 | ADH1p_GAL4-DB_PAC-1(aa1221–1328)_LEU2_AmpR |
| pJW032 | ADH1p_GAL4-DB_PAC-1(aa1221–1328, Δaa1263–1272)_LEU2_AmpR |
| pJW033 | ADH1p_GAL4-DB_PAC-1(aa1221–1328, ERDI1267–1270AAAA)_LEU2_AmpR |
| pJW034 | ADH1p_GAL4-DB_PAC-1(aa1221–1328, GNYQ1263–1266AAAA)_LEU2_AmpR |
| pJW035 | ADH1p_GAL4-AD_PAR-6(aa155–248)_TRP1_AmpR |

### Statistical analysis

All statistical analyses were performed using GraphPad Prism 10. Normality was assessed using the D’Agostino–Pearson omnibus normality test. Data in Figs. 2H, 3C, 4A, 4B(ii), 4C(i), and S3A were analyzed using Kruskal–Wallis tests followed by Dunn’s multiple comparisons tests. Absolute PAR-6::GFP fluorescence intensities (Fig. S4B) were analyzed using Brown–Forsythe and Welch ANOVA tests, without assuming equal variances, followed by Dunnett’s T3 multiple comparisons tests. The three viability categories in Fig. 4C(i) and the two membrane categories in Fig. S4B were analyzed separately. No statistical tests were applied to the distributions of embryonic arrest stages (Fig. 4C(ii)) or the recovery of viable *pac-1; hmp-1(fe4)* strains (Fig. 4D). Viability percentages were analyzed per plate, and fluorescence measurements were analyzed per embryo. Data are presented as mean ± SD, with sample sizes and comparisons specified in the figure legends.

## Supporting information

Data File 1. CRISPR maps

Data File 2. Raw data

Video 1. GFP::PAC-1 in blastomere

## Acknowledgments

We thank members of the M. Boxem, S. van den Heuvel, S. Ruijtenberg, S. Suijkerbuijk, and L. Braccioli groups for helpful discussions. We thank H. Latonas for writing ImageJ analysis macros. We also thank WormBase (Sternberg et al., 2024) and the Biology Imaging Center, Faculty of Sciences, Department of Biology, Utrecht University. CGC1 strain was provided by the Caenorhabditis Genetics Center, which is funded by NIH Office of Research Infrastructure Programs (P40 OD010440).

## Competing interests

The authors declare that they have no competing interests.

## Funding

This work was supported by the European Union’s Horizon 2020 research and innovation program under the Marie Skłodowska-Curie grant agreement No. 675407—PolarNet; Dutch Research Council (NWO) grants 016.VICI.170.165 (https://doi.org/10.61686/TSBYS54071) and OCENW.M.21.002 (https://doi.org/10.61686/ZEFQK46957).

## Data and resource availability

All quantitative data underlying the figures are provided in Data File 2, which contains the individual measured values used to generate all plots in the manuscript. All other data supporting the findings of this study are available within the paper and its supplementary information files. Raw microscopy image files are available from the corresponding author upon reasonable request. *C. elegans* strains are available upon reasonable request.

## Author contributions

Olga D. Jarosińska: Conceptualization, Formal analysis, Investigation, Writing - Original Draft, Writing - Review & Editing, Visualization. Mohamed Attaibi: Investigation, Writing - Review & Editing, Joren M. Woeltjes: Investigation, Writing - Review & Editing, Mike Boxem: Conceptualization, Writing - Original Draft, Writing - Review & Editing, Supervision, Funding acquisition.

## Supplementary figures

**Figure S1.**
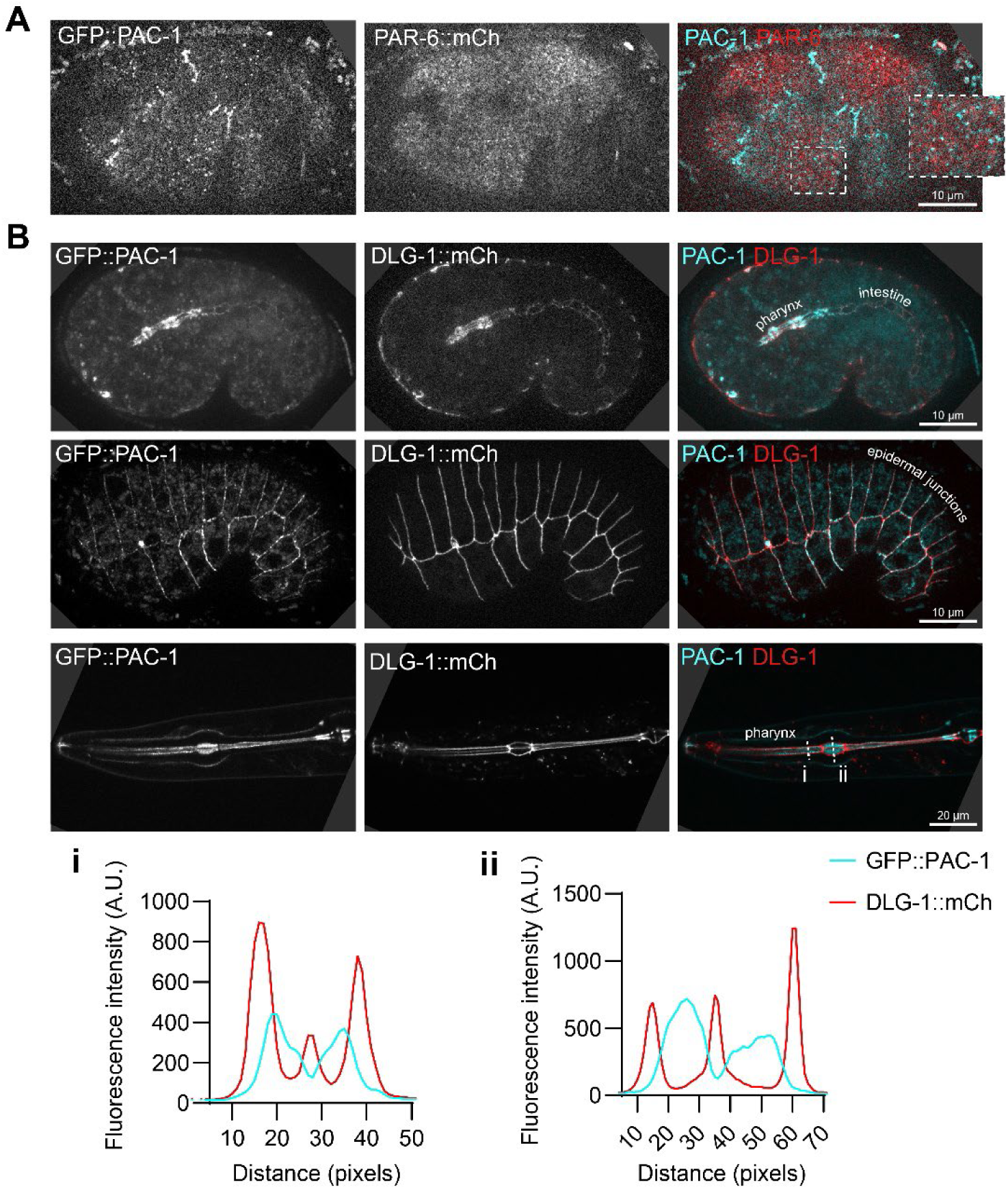
PAC-1 localization during embryonic and larval development. Single-plane spinning-disk confocal images. (A) GFP::PAC-1 and PAR-6::mCherry at contact-free membranes of an approximately five-cell embryo. An enlarged view of the boxed region is shown on the right. (B) GFP::PAC-1 localization relative to the junctional marker DLG-1::mCherry. Dashed lines in (i) and (ii) indicate the positions of intensity profiles shown below. Strains: BOX1416 (A); BOX1392 (B).

**Figure S2.**
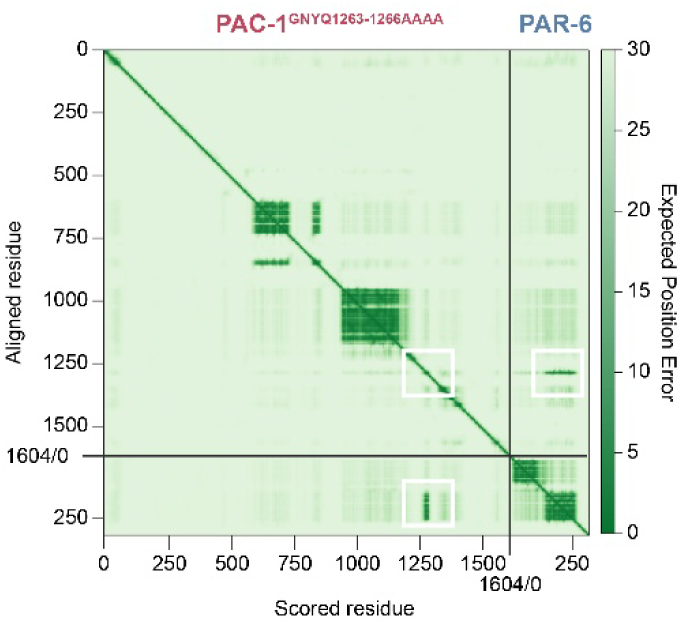
The GNYQ-to-AAAA substitution preserves the predicted PAC-1–PAR-6 interaction. AlphaFold3 model of PAR-6 with full-length PAC-1 carrying the GNYQ-to-AAAA substitution. White boxes highlight the predicted interaction region.

**Figure S3.**
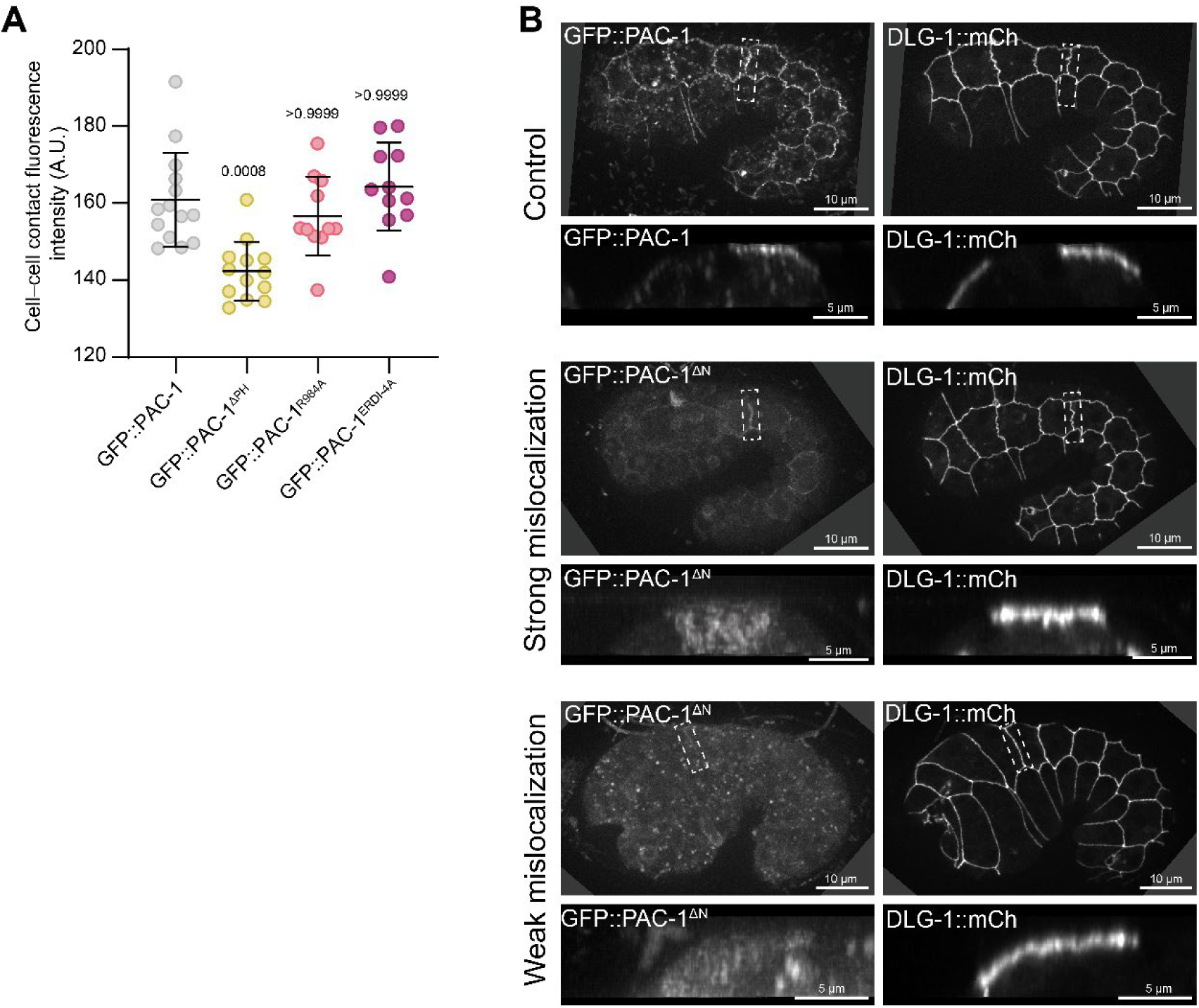
Loss of the N-terminal domain causes lateral mislocalization of GFP::PAC-1 in the embryonic epidermis. (A) GFP::PAC-1 fluorescence intensity at cell–cell contacts in blastomeres carrying the indicated domain mutations. Data are mean ± SD; Kruskal–Wallis test with Dunn’s multiple comparisons test. P values are shown. In plotted order: n = 14, 13, 11, and 11 embryos. (B) Maximum-intensity projections and lateral views of boxed junctional regions showing DLG-1::mCherry and GFP::PAC-1 or GFP::PAC-1[ΔN] in the embryonic epidermis. Strains used: BOX926, BOX1382, BOX957, and BOX1359 (A); BOX1392 and BOX1431 (B).

**Figure S4.**
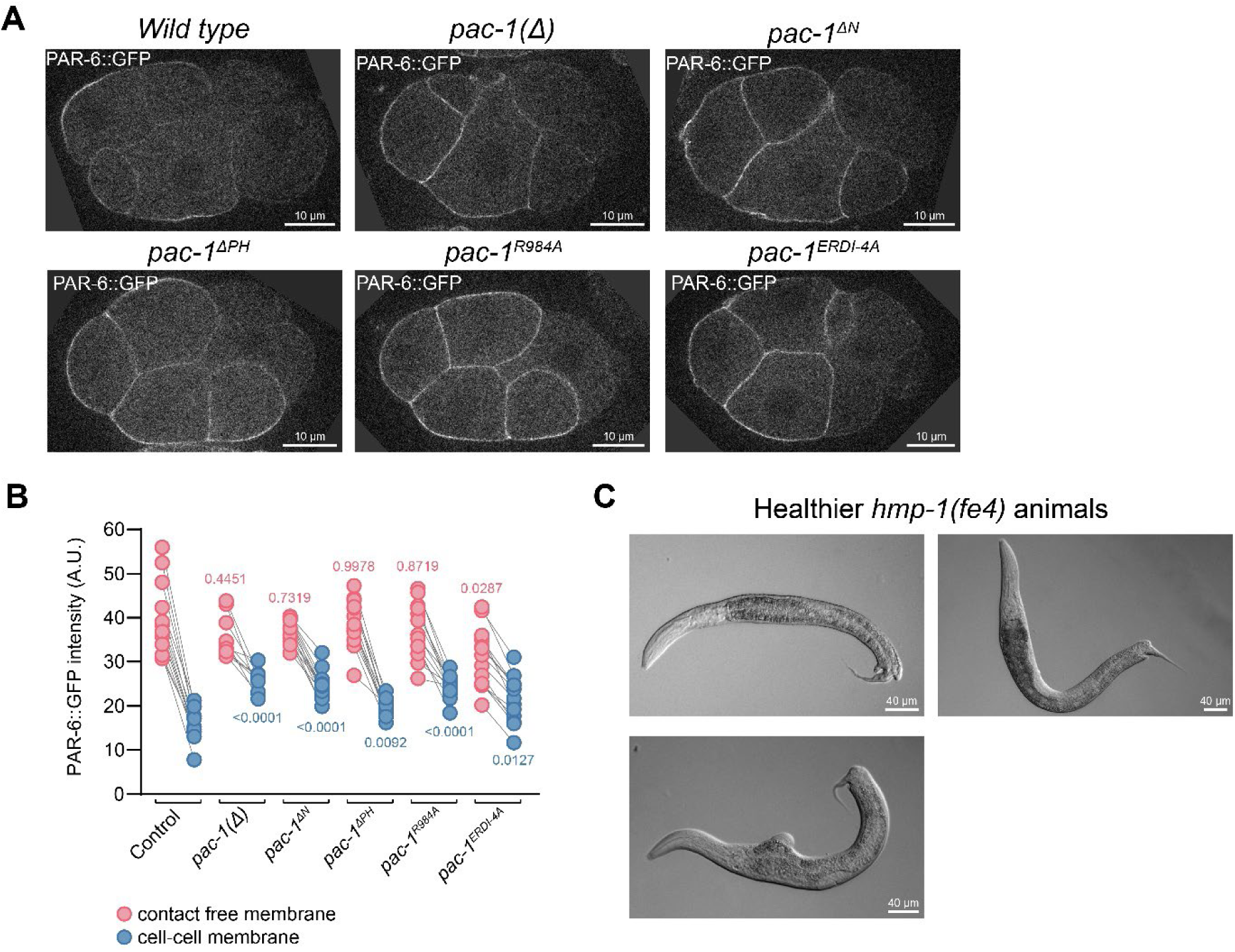
*pac-1* mutations increase PAR-6 levels at cell–cell contacts. (A) Single-plane spinning-disk confocal images of PAR-6::GFP in early embryos carrying the indicated *pac-1* mutations. (B) Absolute PAR-6::GFP fluorescence intensity at contact-free membranes (pink) and cell–cell contacts (blue). Data are mean ± SD. The two membrane categories were analyzed separately using Brown–Forsythe and Welch ANOVA tests with Dunnett’s T3 multiple comparisons correction. P values are color-coded by membrane category. In plotted order: n = 13, 10, 13, 13, 13, and 13 embryos. (C) Representative DIC images of healthier looking *hmp-1(fe4)* animals. Strains used: BOX1142, BOX1358, BOX1313, BOX1314, BOX1167, and BOX1337 (A, B); BOX1348 (C).

## Notes

### Competing Interest Statement

The authors have declared no competing interest.

## References

Abramson, J., Adler, J., Dunger, J., Evans, R., Green, T., Pritzel, A., Ronneberger, O., Willmore, L., Ballard, A. J., Bambrick, J., et al. (2024). Accurate structure prediction of biomolecular interactions with AlphaFold 3. Nature 630, 493–500. 10.1038/s41586-024-07487-w

Anderson, D. C., Gill, J. S., Cinalli, R. M. and Nance, J. (2008). Polarization of the C. elegans Embryo by RhoGAP-Mediated Exclusion of PAR-6 from Cell Contacts. Science 320, 1771–1774. 10.1126/science.1156063

Barcellos, K. S. A., Bigarella, C. L., Wagner, M. V., Vieira, K. P., Lazarini, M., Langford, P. R., Machado-Neto, J. A., Call, S. G., Staley, D. M., Chung, J. Y., et al. (2013). ARHGAP21 Protein, a New Partner of α-Tubulin Involved in Cell-Cell Adhesion Formation and Essential for Epithelial-Mesenchymal Transition *. Journal of Biological Chemistry 288, 2179–2189. 10.1074/jbc.M112.432716

Bertoni, D., Tsenkov, M., Magana, P., Nair, S., Pidruchna, I., Querino Lima Afonso, M., Midlik, A., Paramval, U., Lawal, D., Tanweer, A., et al. (2026). AlphaFold Protein Structure Database 2025: a redesigned interface and updated structural coverage. Nucleic Acids Res 54, D358– D362. 10.1093/nar/gkaf1226

Betschinger, J., Mechtler, K. and Knoblich, J. A. (2003). The Par complex directs asymmetric cell division by phosphorylating the cytoskeletal protein Lgl. Nature 422, 326–330. 10.1038/nature01486

Bilder, D., Li, M. and Perrimon, N. (2000). Cooperative Regulation of Cell Polarity and Growth by *Drosophila* Tumor Suppressors. Science 289, 113–116. 10.1126/science.289.5476.113

Bos, J. L., Rehmann, H. and Wittinghofer, A. (2007). GEFs and GAPs: Critical Elements in the Control of Small G Proteins. Cell 129, 865–877. 10.1016/j.cell.2007.05.018

Brenner, S. (1974). The genetics of Caenorhabditis elegans. Genetics 77, 71–94. 10.1093/genetics/77.1.71

Buckley, C. E. and St Johnston, D. (2022). Apical–basal polarity and the control of epithelial form and function. Nat Rev Mol Cell Biol 23, 559–577. 10.1038/s41580-022-00465-y

Campanale, J. P., Sun, T. Y. and Montell, D. J. (2017). Development and dynamics of cell polarity at a glance. J Cell Sci 130, 1201–1207. 10.1242/jcs.188599

Castiglioni, V. G., Pires, H. R., Bertolini, R. R., Riga, A., Kerver, J. and Boxem, M. (2020). Epidermal PAR-6 and PKC-3 are essential for larval development of C. elegans and organize non-centrosomal microtubules. eLife. 10.7554/eLife.62067

Chan, E. and Nance, J. (2013). Mechanisms of CDC-42 activation during contact-induced cell polarization. Journal of Cell Science 126, 1692–1702. 10.1242/jcs.124594

Dong, W., Lu, J., Zhang, X., Wu, Y., Lettieri, K., Hammond, G. R. and Hong, Y. (2020). A polybasic domain in aPKC mediates Par6-dependent control of membrane targeting and kinase activity. Journal of Cell Biology 219, e201903031. 10.1083/jcb.201903031

Dubois, T., Paléotti, O., Mironov, A. A., Fraisier, V., Stradal, T. E. B., De Matteis, M. A., Franco, M. and Chavrier, P. (2005). Golgi-localized GAP for Cdc42 functions downstream of ARF1 to control Arp2/3 complex and F-actin dynamics. Nat Cell Biol 7, 353–364. 10.1038/ncb1244

Dutta, P., Odedra, D. and Pohl, C. (2019). Planar Asymmetries in the C. elegans Embryo Emerge by Differential Retention of aPARs at Cell-Cell Contacts. Front. Cell Dev. Biol. 7,. 10.3389/fcell.2019.00209

Fic, W., Bastock, R., Raimondi, F., Los, E., Inoue, Y., Gallop, J. L., Russell, R. B. and St Johnston, D. (2021). RhoGAP19D inhibits Cdc42 laterally to control epithelial cell shape and prevent invasion. J Cell Biol 220, e202009116. 10.1083/jcb.202009116

Florian, M. C., Dörr, K., Niebel, A., Daria, D., Schrezenmeier, H., Rojewski, M., Filippi, M.-D., Hasenberg, A., Gunzer, M., Scharffetter-Kochanek, K., et al. (2012). Cdc42 Activity Regulates Hematopoietic Stem Cell Aging and Rejuvenation. Cell Stem Cell 10, 520–530. 10.1016/j.stem.2012.04.007

Garrard, S. M., Capaldo, C. T., Gao, L., Rosen, M. K., Macara, I. G. and Tomchick, D. R. (2003). Structure of Cdc42 in a complex with the GTPase-binding domain of the cell polarity protein, Par6. EMBO J 22, 1125–1133. 10.1093/emboj/cdg110

Ghanta, K. S. and Mello, C. C. (2020). Melting dsDNA Donor Molecules Greatly Improves Precision Genome Editing in Caenorhabditis elegans. Genetics 216, 643–650. 10.1534/genetics.120.303564

Gotta, M., Abraham, M. C. and Ahringer, J. (2001). CDC-42 controls early cell polarity and spindle orientation in C. elegans. Current Biology 11, 482–488. 10.1016/S0960-9822(01)00142-7

Goudreault, M., Gagné, V., Jo, C. H., Singh, S., Killoran, R. C., Gingras, A.-C. and Smith, M. J. (2022). Afadin couples RAS GTPases to the polarity rheostat Scribble. Nat Commun 13, 4562. 10.1038/s41467-022-32335-8

Hall, A. E., Klompstra, D. and Nance, J. (2024). C. elegans Afadin is required for epidermal morphogenesis and functionally interfaces with the cadherin-catenin complex and RhoGAP PAC-1/ARHGAP21. Developmental Biology 511,. 10.1016/j.ydbio.2024.03.007

Hong, Y. (2018). aPKC: the Kinase that Phosphorylates Cell Polarity. F1000Res 7, F1000 Faculty Rev-903. 10.12688/f1000research.14427.1

Hurov, J. B., Watkins, J. L. and Piwnica-Worms, H. (2004). Atypical PKC phosphorylates PAR-1 kinases to regulate localization and activity. Curr Biol 14, 736–741. 10.1016/j.cub.2004.04.007

Hutterer, A., Betschinger, J., Petronczki, M. and Knoblich, J. A. (2004). Sequential Roles of Cdc42, Par-6, aPKC, and Lgl in the Establishment of Epithelial Polarity during Drosophila Embryogenesis. Developmental Cell 6, 845–854. 10.1016/j.devcel.2004.05.003

Jarosińska, O. D., Riga, A., Fahs, H. Z., Woeltjes, J. M., Schmidt, R., Refai, F. S., Gopinadhan, S., Gunsalus, K. C. and Boxem, M. (2026). LGL-1 and the RhoGAP protein PAC-1 redundantly polarize the *Caenorhabditis elegans* embryonic epidermis. Journal of Cell Biology 225, e202601031. 10.1083/jcb.202601031

Jumper, J., Evans, R., Pritzel, A., Green, T., Figurnov, M., Ronneberger, O., Tunyasuvunakool, K., Bates, R., Žídek, A., Potapenko, A., et al. (2021). Highly accurate protein structure prediction with AlphaFold. Nature 596, 583–589. 10.1038/s41586-021-03819-2

Katoh, M. and Katoh, M. (2004). Identification and characterization of human ARHGAP23 gene in silico. International Journal of Oncology 25, 535–540. 10.3892/ijo.25.2.535

Klompstra, D., Anderson, D. C., Yeh, J. Y., Zilberman, Y. and Nance, J. (2015). An instructive role for C. elegans HMR-1/E-cadherin in translating cell contact cues into cortical polarity. Nat Cell Biol 17, 726–735. 10.1038/ncb3168

Koorman, T., Klompstra, D., Van Der Voet, M., Lemmens, I., Ramalho, J. J., Nieuwenhuize, S., Van Den Heuvel, S., Tavernier, J., Nance, J. and Boxem, M. (2016). A combined binary interaction and phenotypic map of C. elegans cell polarity proteins. Nat Cell Biol 18, 337–346. 10.1038/ncb3300

Kroll, J. R., Remmelzwaal, S. and Boxem, M. (2021). CeLINC, a fluorescence-based protein-protein interaction assay in Caenorhabditis elegans. Genetics 219, iyab163. 10.1093/genetics/iyab163

Lemmers, C., Michel, D., Lane-Guermonprez, L., Delgrossi, M.-H., Médina, E., Arsanto, J.-P. and Le Bivic, A. (2004). CRB3 Binds Directly to Par6 and Regulates the Morphogenesis of the Tight Junctions in Mammalian Epithelial Cells. MBoC 15, 1324–1333. 10.1091/mbc.e03-04-0235

Liu, X.-F., Ishida, H., Raziuddin, R. and Miki, T. (2004). Nucleotide Exchange Factor ECT2 Interacts with the Polarity Protein Complex Par6/Par3/Protein Kinase Cζ (PKCζ) and Regulates PKCζ Activity. Molecular and Cellular Biology 24, 6665–6675. 10.1128/MCB.24.15.6665-6675.2004

Maiden, S. L., Harrison, N., Keegan, J., Cain, B., Lynch, A. M., Pettitt, J. and Hardin, J. (2013). Specific Conserved C-terminal Amino Acids of *Caenorhabditis elegans* HMP-1/α-Catenin Modulate F-actin Binding Independently of Vinculin*. Journal of Biological Chemistry 288, 5694–5706. 10.1074/jbc.M112.438093

Nunes de Almeida, F., Walther, R. F., Pressé, M. T., Vlassaks, E. and Pichaud, F. (2019). Cdc42 defines apical identity and regulates epithelial morphogenesis by promoting apical recruitment of Par6-aPKC and Crumbs. Development 146, dev175497. 10.1242/dev.175497

Olofsson, B. (1999). Rho Guanine Dissociation Inhibitors: Pivotal Molecules in Cellular Signalling. Cellular Signalling 11, 545–554. 10.1016/S0898-6568(98)00063-1

Penkert, R. R., DiVittorio, H. M. and Prehoda, K. E. (2004). Internal recognition through PDZ domain plasticity in the Par-6–Pals1 complex. Nat Struct Mol Biol 11, 1122–1127. 10.1038/nsmb839

Pichaud, F., Walther, R. F. and Nunes de Almeida, F. (2019). Regulation of Cdc42 and its effectors in epithelial morphogenesis. J Cell Sci 132, jcs217869. 10.1242/jcs.217869

Rodriguez-Boulan, E. and Macara, I. G. (2014). Organization and execution of the epithelial polarity programme. Nat Rev Mol Cell Biol 15, 225–242. 10.1038/nrm3775

Sanchez Bassères, D., Vedelago Tizzei, E., Duarte, A. A., Costa, F. F. and Teresinha Olalla Saad, S. (2002). ARHGAP10, a novel human gene coding for a potentially cytoskeletal Rho-GTPase activating protein. Biochemical and Biophysical Research Communications 294, 579–585. 10.1016/S0006-291X(02)00514-4

Schiestl, R. H. and Gietz, R. D. (1989). High efficiency transformation of intact yeast cells using single stranded nucleic acids as a carrier. Curr Genet 16, 339–346. 10.1007/BF00340712

Schmidt, A. and Hall, A. (2002). Guanine nucleotide exchange factors for Rho GTPases: turning on the switch. Genes Dev. 16, 1587–1609. 10.1101/gad.1003302

Sousa, S., Cabanes, D., Archambaud, C., Colland, F., Lemichez, E., Popoff, M., Boisson-Dupuis, S., Gouin, E., Lecuit, M., Legrain, P., et al. (2005). ARHGAP10 is necessary for α-catenin recruitment at adherens junctions and for Listeria invasion. Nat Cell Biol 7, 954–960. 10.1038/ncb1308

St Johnston, D. and Ahringer, J. (2010). Cell polarity in eggs and epithelia: parallels and diversity. Cell 141, 757–774. 10.1016/j.cell.2010.05.011

Sternberg, P. W., Van Auken, K., Wang, Q., Wright, A., Yook, K., Zarowiecki, M., Arnaboldi, V., Becerra, A., Brown, S., Cain, S., et al. (2024). WormBase 2024: status and transitioning to Alliance infrastructure. Genetics 227, iyae050. 10.1093/genetics/iyae050

Stolpner, N. J., Manzi, N. I., Su, T. and Dickinson, D. J. (2023). Apical PAR protein caps orient the mitotic spindle in C. elegans early embryos. Curr Biol 33, 4312–4329.e6. 10.1016/j.cub.2023.08.069

Tanentzapf, G. and Tepass, U. (2003). Interactions between the crumbs, lethal giant larvae and bazooka pathways in epithelial polarization. Nat Cell Biol 5, 46–52. 10.1038/ncb896

Whitney, D. S., Peterson, F. C., Kittell, A. W., Egner, J. M., Prehoda, K. E. and Volkman, B. F. (2016). Binding of Crumbs to the Par-6 CRIB-PDZ Module Is Regulated by Cdc42. Biochemistry 55, 1455–1461. 10.1021/acs.biochem.5b01342

Wu, C.-F., Savage, N. S. and Lew, D. J. (2013). Interaction between bud-site selection and polarity-establishment machineries in budding yeast. Phil. Trans. R. Soc. B 368, 20130006. 10.1098/rstb.2013.0006

Yamanaka, T., Horikoshi, Y., Suzuki, A., Sugiyama, Y., Kitamura, K., Maniwa, R., Nagai, Y., Yamashita, A., Hirose, T., Ishikawa, H., et al. (2001). PAR-6 regulates aPKC activity in a novel way and mediates cell-cell contact-induced formation of the epithelial junctional complex. Genes to Cells 6, 721–731. 10.1046/j.1365-2443.2001.00453.x

Yamanaka, T., Horikoshi, Y., Sugiyama, Y., Ishiyama, C., Suzuki, A., Hirose, T., Iwamatsu, A., Shinohara, A. and Ohno, S. (2003). Mammalian Lgl Forms a Protein Complex with PAR-6 and aPKC Independently of PAR-3 to Regulate Epithelial Cell Polarity. Current Biology 13, 734– 743. 10.1016/S0960-9822(03)00244-6

Yamanaka, T., Horikoshi, Y., Izumi, N., Suzuki, A., Mizuno, K. and Ohno, S. (2006). Lgl mediates apical domain disassembly by suppressing the PAR-3-aPKC-PAR-6 complex to orient apical membrane polarity. Journal of Cell Science 119, 2107–2118. 10.1242/jcs.02938

Zilberman, Y., Abrams, J., Anderson, D. C. and Nance, J. (2017). Cdc42 regulates junctional actin but not cell polarization in the *Caenorhabditis elegans* epidermis. Journal of Cell Biology 216, 3729–3744. 10.1083/jcb.201611061

